# Genomic indicators link habitat specialization to population isolation and inbreeding in butterflies

**DOI:** 10.64898/2026.12.23.776352

**Authors:** Zachary J. Nolen, Isolde van Riemsdijk, Magne Friberg, Maj Rundlöf, Lars B. Pettersson, Anna Runemark

**Affiliations:** Department of Biology, Lund University; Globe Institute, Section for Hologenomics, University of Copenhagen

## Abstract

In the face of an ongoing loss of insect diversity, efficient tools are required for assessing risk and prioritizing conservation action. Classic abundance monitoring schemes often lack localized resolution and are unable to identify patterns of genomic erosion, a process that follows population isolation and decline and continues even when populations stabilize. Here, we supplement sixteen years of abundance monitoring data with genomic data for twelve butterfly species to identify patterns of genomic erosion and local demographic declines in the context of extensive historical grassland loss in southern Sweden. We identify stronger population genetic structure, declining and low contemporary effective population sizes, and greater levels of recent inbreeding in the two grassland specialist species compared to the more common and widespread species. Abundance monitoring data for specialists were scarce in the study area, preventing locally resolved estimates and only supporting a region-wide declining trend in one of the two *specialist* species. In an isolated peninsular locality where abundance data were sparse for several species, we detected effective population size declines or bottlenecks in several widespread species. Our findings show that estimates of contemporary effective population size and runs of homozygosity provide a complement to abundance monitoring by identifying genomic erosion as well as local patterns of demographic decline missed by abundance data alone.

## Introduction

*“Nature has introduced great variety into the landscape, but man has displayed a passion for simplifying it.”* (Carson 1962). Declines in biodiversity over the last 500 years, resulting from species extinctions and population declines, are drastically altering global ecosystems (Dirzo et al. 2014). Reductions in insect biomass and abundance have recently drawn considerable attention (Hallmann et al. 2017; Seibold et al. 2019; van Klink et al. 2020; Edwards et al. 2025). Terrestrial insect abundance has declined by approximately 11% per decade globally (van Klink et al. 2020). Regional declines can exceed this rate considerably, like in German estimates of flying insect biomass declining 76% over 27 years (Hallmann et al. 2017) and grassland arthropods declining by 67% over a decade (Seibold et al. 2019).

Landscape change driven by urbanization and agricultural intensification or abandonment is a major contributor to insect population declines, primarily through habitat loss and fragmentation (Seibold et al. 2019; Raven & Wagner 2021; Wagner et al. 2021; Shipley et al. 2024). In the past century, agricultural changes have considerably reduced European areas covered by semi-natural grasslands, which have been maintained for centuries for grazing and fodder (Eriksson et al. 2002; Aune et al. 2018; Shipley et al. 2024). These landscape changes confine grassland insect species in increasingly small and fragmented habitats, increasing the species’ risk of decline and extinction (Hanski 1999). Consistent with this, arthropod declines have been more pronounced in grasslands in landscapes with higher agricultural cover (Clough et al. 2014; Seibold et al. 2019). Loss of insect species and biomass is expected to destabilize these grassland ecosystems, as insects play key roles in food webs and provide valuable ecosystem functions (Yang & Gratton 2014), such as pollination of typical semi-natural grassland plants (Shipley et al. 2024; Prangel et al. 2024).

Given the abundance and importance of insects, surprisingly little is known about how declines in abundance and population size have affected population genetic structure and diversity. Instead, most conservation genetic studies to date concern endangered vertebrates (Webster et al. 2023). Genetic diversity is expected to decline as populations become smaller and more isolated (Booy et al. 2000). The loss of genetic diversity within species is predicted to reduce adaptive potential (Barrett & Schluter 2008; Markert et al. 2010). Large declines in genetic diversity may also lead to inbreeding and decreased fitness through accumulation and expression of deleterious variation (Mathur & DeWoody 2021; Bertorelle et al. 2022). Thus, declines in genetic diversity have the potential to reinforce population decline and push populations into an ‘extinction vortex’ (Gilpin & Soulé 1986; Fagan & Holmes 2006). However, interpretation of genetic metrics in conservation monitoring can be challenging. For example, levels of genetic diversity can vary considerably across species and have been estimated to have only a weak association with adaptive potential in cross-species comparisons (Abson et al. 2026). Interpretation is further complicated by a lag between population decline and isolation and subsequent genomic erosion. Genomic erosion can continue even once a population stabilizes demographically, creating a genetic extinction debt that contributes to extinction debts at the community level (Gargiulo et al. 2025; Liu et al. 2025). Classic population monitoring relies on abundance counts and presence/absence assessments of species, which alone are unable to detect genomic erosion or link declines in abundance to the realization of genetic extinction debt. Effective conservation management thus requires incorporation of genetic metrics that are relevant across species and provide early indications of genomic erosion, before it contributes to further decline (Hoban et al. 2021).

Investigation into genetic erosion across insect species is a daunting task, but considerable insights can be gleaned using a selection of suitable species as indicators. Indicator species are those whose patterns inform not only the conservation status of the focal species, but also similar species and the status of an ecosystem. For terrestrial insect population dynamics, butterflies are key indicators due to their sensitivity to environmental change (Thomas 2005; van Swaay et al. 2008). Variation in habitat specialization and dispersal capability across butterfly indicator species provides insights into variable responses to environmental change. For instance, butterfly monitoring revealed differential species declines in habitat generalists and specialists and showed that species assemblages are increasingly dominated by generalists (Habel et al. 2016). In Europe, a set of specialist and widespread butterfly species has been selected as indicators of grassland ecosystem condition and are extensively monitored in national programs (van Swaay et al. 2026). Investigation of genetic erosion in this set of species has the potential to uncover threats from loss of functional connectivity and inbreeding not possible using population abundance data alone.

In this study, we take advantage of the European Grassland Butterfly Indicator species (van Swaay et al. 2026), comparing both widespread and specialist category species to each other and to nationally common species to investigate the extent to which genetic erosion may affect grassland insects with differing ecologies in a human-dominated landscape. Utilizing whole-genome data for twelve species from three local sampling areas in an intensively managed agricultural landscape in southern Sweden, we assess metrics of genetic diversity, differentiation, inbreeding, and recent demographic history to infer whether genetic erosion is a concern in these species and which metrics most clearly communicate this. We compare the results of genetic diversity metrics with abundance monitoring data of the same species in the same geographic region from the past 16 years, identifying signals of genomic erosion in species where monitoring data is scarce, or abundance trends are uncertain. By combining classical abundance monitoring with genetic sampling, we demonstrate how inclusion of certain genetic metrics can complement abundance monitoring by identifying locally resolved signals of genomic erosion.

## Methods

### Sampling and whole-genome re-sequencing

To assess if habitat loss has negatively impacted genetic diversity in grassland associated butterflies, we selected eight species from the 17 species included in the European Grassland Butterfly Indicator (van Swaay et al. 2026) based on their presence in the study region of Skåne (Figure 1; Table S1). Of the eight species from the Indicator we included, two are categorized as specialist species (hereafter *specialist* species) and six as widespread species (hereafter *widespread* species). As a comparison, we sampled Sweden’s five most common species in 2020 (hereafter *common* species) (Pettersson et al. 2022), one of which is also a *widespread* indicator (Figure 1; Table S1). To assess local patterns of genetic diversity and differentiation, we sampled individuals in a geographically stratified way, focusing on three target subregions within agriculturally dominated landscapes: two coastal subregions in the south (referred to as ‘southwest’ and ‘southeast’ hereafter) and a central subregion of Skåne (referred to as ‘central’ hereafter; Figure 1). Individuals of each of the study species were hand caught during field seasons in 2020 -2022 at sample sites within each of the subregions, with sample sites in different study subregions separated by ∼40 - 85 km (Figure 1; Table S2). To investigate subregion specific patterns of genetic diversity, we aimed for a minimum sampling of four individuals of each species from each of these three geographic subregions, as four individuals typically provide comparable estimates to larger sample sizes for mean population heterozygosity and *F*_ST_ for whole-genome estimates in butterflies (Nolen et al. 2024). In four cases we were able to collect samples in a subregion for a species, but not up to four: *Aglais urticae* in the southwest (*n* = 1), *Coenonympha pamphilus* in central (*n* = 2), *Lycaena phlaeas* in southwest (*n* = 2), and *Ochlodes sylvanus* in southeast (*n* = 2). These samples were included in downstream analyses unless otherwise noted.

**Figure 1.**
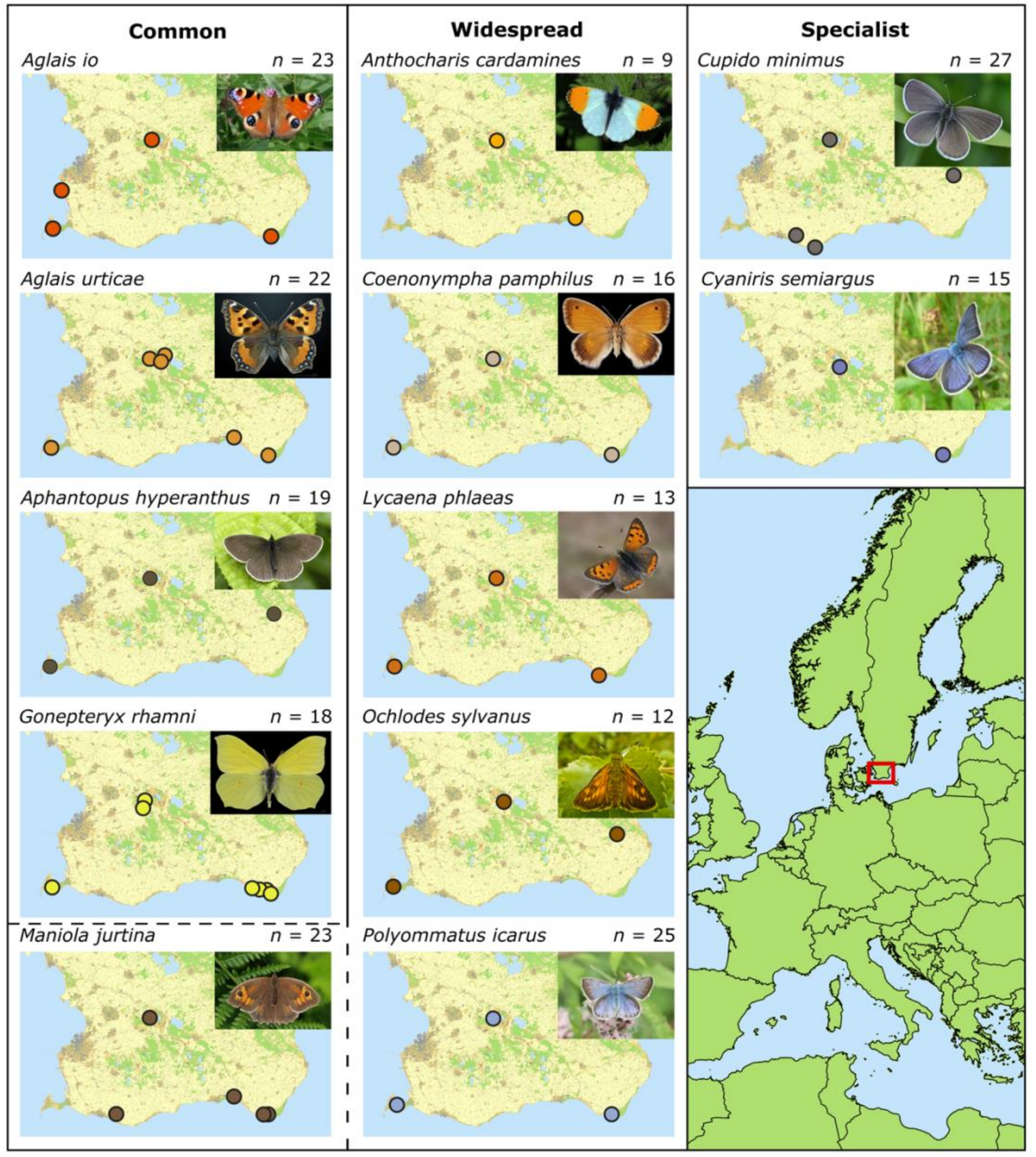
Maps of sample sites for each of the species included in this study, with species names and sample size (*n*) indicated at the bottom of the maps. Species categories are: “*common*” for the five most common species in Sweden in 2020, “*widespread*” for European Grassland Butterfly Indicator widespread species, and “*specialist*” for specialist Indicator species. Photos copyright of the following photographers and shared here under the indicated licenses: *L. phlaeas* - xulescu_g, *C. semiargus* - gailhampshire (CC BY-SA 2.0); *A. hyperantus* - James K. Lindsey, *C. minimus* - Zeynel Cebeci, *P. icarus* – Kristian Peters, *O. sylvanus* - Ocrdu (CC BY-SA 3.0); *A. io* - Uoaei1, *A. urticae*, *G. rhamni*, *C. pamphilus* - Didier Descouens, *A. cardamines* & *M. jurtina* - Charles J. Sharp (CC BY-SA 4.0).

We extracted DNA from the head and thorax or legs of each individual using the Qiagen DNeasy Blood & Tissue Kit (Cat. No. 69504), MagMAX CORE Nucleic Acid Purification Kit (Cat. No. A32700), or Mag-Bind Blood & Tissue DNA HDQ 96 Kit (Cat. No. M6399) with the KingFisher Flex System according to the respective manufacturer’s protocols. Samples collected in the summer of 2020 were prepared as Illumina DNA PCR-free libraries, while samples collected in 2021 and 2022 were prepared using the Illumina Nextera DNA Flex protocol (Table S2). Libraries of both types were prepared and then paired-end sequenced (2 x 150 bp) on the NovaSeq 6000 platform by the National Genomics Infrastructure Stockholm within SciLifeLab or, in the case of *Ag. urticae* samples, BMKgene.

### Assembly and genotyping

We processed and mapped raw sequencing data and performed several genomic analyses per species using the PopGLen v.0.4.1 pipeline (Nolen 2025), a Snakemake v.8.25.5 pipeline (Mölder et al. 2021) to generate genotype likelihoods based on low to medium coverage sequencing data and perform population genomic analyses. Briefly, we trimmed adapters and poly-G tails using fastp v.0.23.4 (Chen et al. 2018), then mapped trimmed reads with BWA-MEM v.0.7.18 (Li 2013) to separate reference genomes for the majority of the species (see Table S1; Bisschop et al. 2021; Lohse et al. 2021a, 2021b, 2021c, 2023a, 2023b, 2023c; Mead et al. 2021; Ebdon et al. 2022; Wright et al. 2025). However, no reference genome is available for *Co. pamphilus*, which is instead mapped to the genome of *Coenonympha arcania* (Vila et al. 2025). After mapping, we removed PCR duplicates with Picard v.3.2.0 (Broad Institute 2019), realigned sequences around indels with GATK IndelRealigner v.3.8 (van der Auwera & O’Connor 2020) and clipped overlapping reads with BamUtil v1.0.15 (Jun et al. 2015). We followed a sites-based filtering scheme (as in e.g. Pečnerová et al. 2021) to generate a list of filtered genomic positions in autosomal regions for each species, excluding scaffolds shorter than 1 Mb, repeat regions, and regions with extremely low or high global sequencing coverage using BEDTools v.2.31.1 (Quinlan & Hall 2010). The final proportion of the genome for which data were retained ranged between 19.8% and 55.8% for the study species, with variation largely arising from differences in repeat content and from lower genome coverage in species mapped to a related species reference (see Table S3). We used the GATK model in ANGSD v.0.940 (Korneliussen et al. 2014; van der Auwera & O’Connor 2020) to calculate genotype likelihoods for sites passing these filters to use in subsequent analyses, except where stated otherwise.

### Population structure analysis

We formally tested for the presence of population structure with an admixture analysis for one to four ancestral clusters (*K*) in NGSAdmix v.33 (Skotte et al. 2013). As input, we used ANGSD to call single nucleotide polymorphisms within each species with a SNP p-value of 1e-6 and a minimum minor allele frequency of 0.05, then pruned SNPs for linkage disequilibrium using ngsLD v.1.2.0 (Fox et al. 2019) and the recommended prune_graph tool v.0.3.2 (Vieira 2023). We estimated relatedness between all individuals using the IBSrelate SFS-based method (Waples et al. 2019) as implemented in NGSrelate (Hanghøj et al. 2019), then removed a single member of any pair of fourth-degree or closer relatives, as these can influence the results of population structure analyses (Table S4). We ran up to 100 replicate NGSAdmix runs for each value of *K*. The ‘best fit’ replicate for each species was selected following the approach described in Pečnerová et al. (2021), selecting the best fit value of *K* as the highest value for which the three highest likelihood replicates successfully converged to within two log-likelihood units of each other. If for a given species no value of *K* converged after 100 replicates, we selected one cluster as the ‘best fit’. We assessed the quality of the model fit additionally with evalAdmix v.0.961 (Garcia-Erill & Albrechtsen 2020).

### Genetic diversity, differentiation, and inbreeding

We estimated genetic diversity using individual estimates of heterozygosity using ANGSD. First, we generated single sample site allele frequency (SAF) files, which were used to generate a single sample site frequency spectrum (SFS) with realSFS, included with ANGSD. We then calculated individual heterozygosity by dividing the count of heterozygous sites in the SFS by the total count of sites.

Genetic differentiation between sampled populations was used as an approximation of functional connectivity, the rationale being that higher differentiation would correspond to lower functional connectivity (Nolen et al. 2024). We calculated global weighted pairwise *F*_ST_ between pairs of populations with realSFS with ANGSD and the Hudson estimator (Hudson et al. 1992), which is less sensitive to small or uneven sample sizes (Bhatia et al. 2013). To classify samples into populations, we included individuals sampled within 15 km of each other in the same population, meaning all species had the default assumption of one sampled ‘population’ per subregion. We then split samples into separate populations if the admixture analysis indicated a best fit model where samples within a subregion clustered separately. Reference to ‘populations’ in the results refer to populations classified in this way.

We assessed rates of recent and background inbreeding within population by estimating the inbreeding coefficient *F_RoH_*, which corresponds to the proportion of the autosomal genome that exists in runs of homozygosity (*RoH*) longer than a specified length (McQuillan et al. 2008). We estimated runs of homozygosity using BCFtools/RoH v.1.21 (Narasimhan et al. 2016) using genotype calls. We called genotypes per individual using BCFtools multiallelic caller v.1.21 (Danecek et al. 2021), using reads with a mapping and base quality greater or equal to 30. We filtered out indels, SNPs within 5 bp of indels, and genotypes with a sequencing depth less than 6, then set heterozygous calls where one allele was supported by less than 20% of the reads to “missing”. We then filtered to biallelic SNPs with missing data in <20% of individuals. We estimated runs of homozygosity using only the genotype calls (-G30) and using a constant recombination rate estimated as the total approximated genetic map length divided by the total physical length of the autosomes, assuming a sex-averaged map length of 25 cM per chromosome based on the expectation of a male-specific genetic map length of 50 cM per chromosome and no recombination in females (Mackintosh et al. 2019; see Table S1 for estimated recombination rates). As we did not have sufficient sample sizes to estimate allele frequencies per population, we set a default allele frequency of 0.4, and ignored homozygous reference genotypes, which can inflate estimates of *F_RoH_* when using a default allele frequency and no minor allele frequency filter (Nolen et al. 2026). We calculated *F_RoH_* for each individual as the cumulative length of runs of homozygosity >100 kb divided by the total length of the autosomes.

To account for the low number of *specialist* species in our dataset (n = 2), we used two-sided exact permutation tests to assess whether *specialist* and non-*specialist* species differed in heterozygosity, *F_RoH_*, and *F*_ST_. For each metric, we calculated the difference in species means between *specialist* vs. non-*specialist* species. We then reallocated *specialist* status among species, evaluating the difference in group means for all possible combinations (66 for 12 species with 2 *specialists*, with the smallest attainable p-value being 0.015 when the observed value is the most extreme of all permutations). We assessed significance by comparing the observed difference to this null distribution.

### Recent demographic history

We estimated recent changes in contemporary effective population size (*N_e_*) using the linkage disequilibrium (LD) based approach implemented in the software GONE (Santiago et al. 2020). The analysis uses a genetic algorithm to search for a sequence of historical *N_e_* values that best explains the observed LD spectrum, and the model includes the cumulative contributions of all previous generations. As *N_e_* is most accurately estimated within either metapopulations with high migration and no differentiation, or separate populations without substructure (Novo et al. 2023), we estimated it separately for each population, using the same criteria for population assignment as we did for estimates of *F*_ST_.

In addition, by separating out relatively distantly (>15 km) sampled individuals in this analysis, we reduce the chance of merging groups of individuals that may violate an assumption of panmixia, but with too weak genetic structure to be identified by the admixture analyses at our sample size. We excluded *Ag. urticae* in the southwest from this analysis due to too small sample size (*n =* 1). We performed this analysis using the genotype calls from the inbreeding analyses. As higher effective population sizes require more individuals to precisely estimate *N_e_* using the GONE approach (Santiago et al. 2020), estimates for the species with extremely large effective population sizes should be considered as more imprecise. We visualized changes in effective population size over the past 100 years, which corresponds to 100 generations for most study species. However, in the study area, *Polyommatus icarus* typically has two generations per year, and we visualized 200 generations in this species to account for this. Finally, as we frequently observed a sharp drop in *N_e_* in the most recent bin of generations (Figure S1) that appears to be an artifact related to small sample size (Santiago et al. 2020), we did not include estimates of the most recent four generations. As this jump in size was almost always in a downward direction to a very small size (*N_e_* < 100), we treated the *N_e_* at generation five as the most recent *N_e_*, thus providing a more conservative estimate of genetic erosion. We assessed differences in *N_e_* between *specialist* and non-*specialist* species using the same permutation testing design as for heterozygosity, *F_RoH_*, and *F*_ST_.

### Analysis of monitoring data

To address whether reductions in genetic diversity reflect observable population abundance declines, we analyzed local and regional trends in species abundance using monitoring data from the Swedish Butterfly Monitoring Scheme (Pettersson 2026; Pettersson & Arnberg 2026) over the period 2010 - 2025. We first explored the data resolution, extracting count data in buffers of nine different scales ranging from 0.5 to 20 km around each of the sample sites, as well as for the whole province of Skåne which encompasses all sites (Figure S2). As monitoring data were non-randomly distributed and sparse at smaller buffer sizes (Figure S2), we selected data from 20 km buffers and the entire province for the trend fitting analyses, to maximize data within buffers without overlap between subregions. We have previously shown that this scale captures land cover effects on genetic diversity in one of the study species (Nolen et al. 2024). We fit trends per species for data points in each of the three subregion buffers, the union of these buffers, and Skåne as a whole using the R package rtrim v.2.4.0 (Bogaart et al. 2020), based on the software TRends & Indices for Monitoring Data (Pannekoek 2001). TRIM attempts to fit a trend to the available data according to its model structure. If there are major gaps in the time series at individual sites or high variability in estimates, no trend will be fitted or the fitted trend will have high uncertainty. TRIM implements Wald-tests to determine whether the fit slope parameter significantly differs from zero.

## Results

### Population structure

Genomic clustering differed among the butterfly groups, suggesting differences in functional connectivity. For most of the *common* and *widespread* species, the best supported model identified a single cluster across the study area (Figure 2A, S3, & S4; Table S5), consistent with gene flow among sites and thus high functional connectivity. The best supported number of genetic clusters was greater than one for only one *common* (*Aphantopus hyperantus*) and one *widespread* species (*Co. pamphilus*). In both these species the second genetic cluster included individuals from a peninsula in the southwest subregion, separate from those in the central and southeast subregions (Figure S3). In the two *specialist* species, all sampled localities formed separate genetic clusters. For *Cyaniris semiargus*, which was sampled in the central and southeast subregions only, individuals from each subregion formed a separate cluster (Figure S3). For *Cupido minimus*, individuals sampled in all three subregions formed distinct genetic clusters (Figure S3). Furthermore, two *Cu. minimus* sampling localities in the southwestern subregion, only ∼8 km apart (see map in Figure 1), also formed separate clusters. These two localities were therefore treated as separate populations in subsequent population-level analyses to avoid biased estimates due to combining genetically differentiated groups.

**Figure 2.**
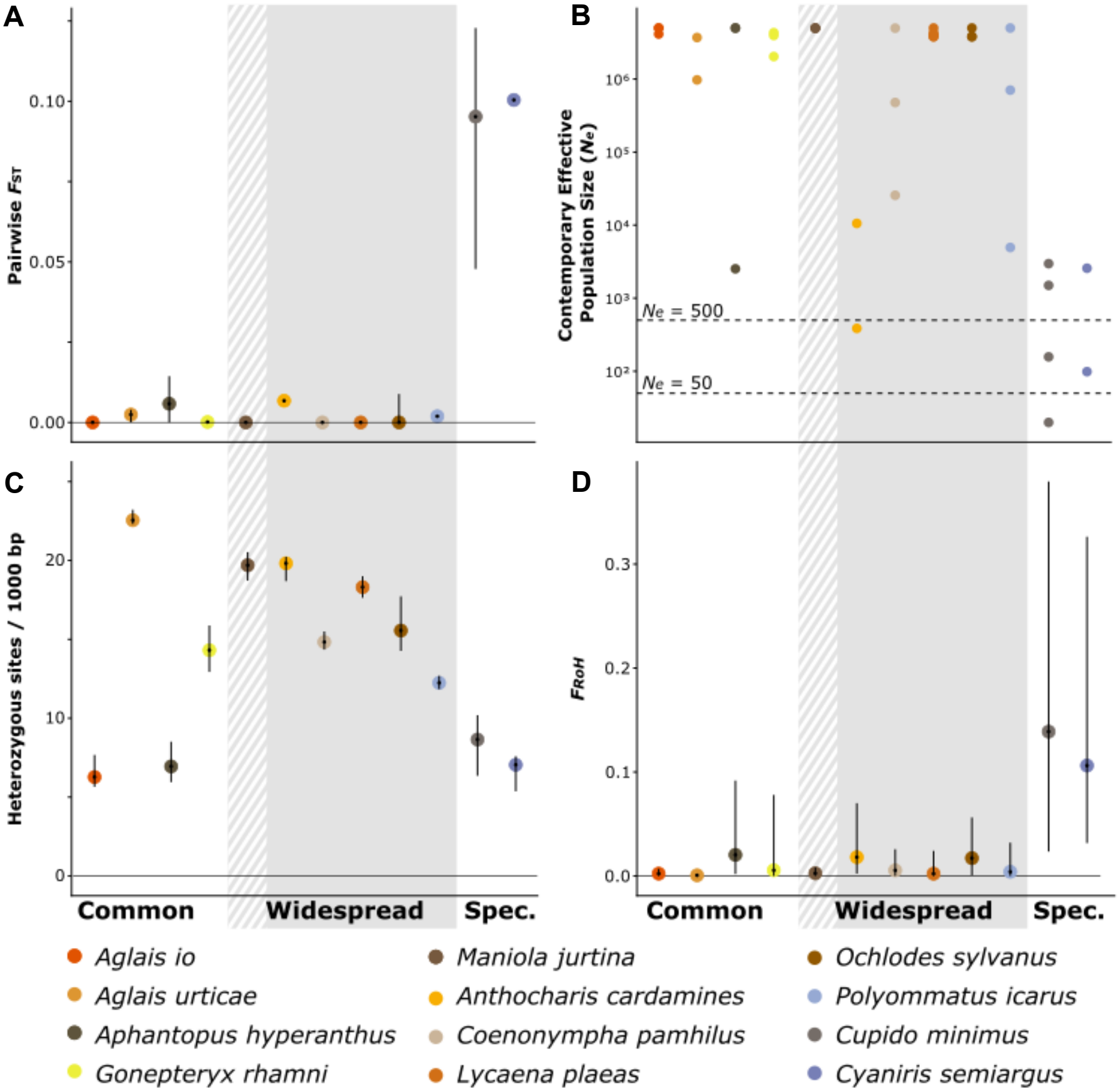
A) Pairwise *F*_ST_ between sampled populations for each species. B) Contemporary effective population sizes (*N_e_*) five generations before sampling per population based on GONE analyses. C) Individual heterozygosity per 1 000 base pairs for each species. D) Individual inbreeding coefficients, *F_RoH_*, corresponding to the proportion of the autosomal genome that exists in runs of homozygosity >100 kb. Points and bars in A, C, and D represent the mean and total range of estimates, respectively, for each species.

Patterns of genetic differentiation are largely consistent with the findings from the clustering approach. Most of the *common* and *widespread* species have *F*_ST_ estimates of zero among the three subregion populations (Figure 2A; Table S6). Of the *common* and *widespread* indicator species, *Ag. urticae* (best fit *K =* 1), *Anthocharis cardamines* (best fit *K* = 1), *Ap. hyperantus* (best fit *K =* 2), *Gonepteryx rhamni* (best fit *K* = 1), *O. sylvanus* (best fit *K* = 1), and *Po. icarus* (best fit *K* = 1) had at least one population pair with *F*_ST_ estimates greater than zero, but all still less than 0.02. *Coenonympha pamphilus* is the only species where the admixture analyses select a best fit *K* greater than one, but where *F*_ST_ does not exceed zero. In the two *specialist* species, *F*_ST_ is always greater than 0.04, with species mean values 0.096 higher than in non-*specialist* species (exact permutation test, *p* = 0.015). Estimates for *Cu. minimus* range from 0.048 between the central and eastern subregion, up to 0.123, between the eastern subregion and the southwestern subregion site Smygehuk. As *Cy. semiargus* is only sampled at two localities, one in the central and one in the southeast subregion, there is a single estimate of 0.100 for this species.

### Genetic diversity

Estimates of genome-wide individual heterozygosity varied between species from 5.37 - 23.22 heterozygous sites per 1 000 bp (Figure 2C, Table S2). While estimates of heterozygosity in *specialist* species tended to be lower than in non-*specialist* species overall, *specialist* status was not a strong predictor of heterozygosity (exact permutation test, *p =* 0.136), as heterozygosity levels were comparable to those of two of the *common* species (Figure 2C). A pattern of group specific genomic erosion, however, emerges from analyses of runs of homozygosity. The mean individual inbreeding coefficient, *F_RoH_*, estimated for the *specialist* species was 0.115 higher than for the non-*specialist* species (exact permutation test, *p* = 0.015), with a mean inbreeding coefficient of 0.139 (range: 0.024 - 0.379) and 0.106 (range: 0.032 - 0.326) in *Cu. minimus* and *Cy. semiargus*, respectively (Table S2). In comparison, the *common* and *widespread* species had means ranging from <0.001 to 0.020, with no individuals having inbreeding coefficients greater than 0.1 (Table S2). *Common* and *widespread* species with higher maximum estimated inbreeding coefficients also had the highest estimates of *F*_ST_ for their respective groups (Figure 2A&D).

### Effective population size trends

All species categories include species that show fluctuations in effective population size in the past 100 years in at least one subregion (Figure 3; Figure S5), with fluctuations being more common in the southwest subregion. Generally, *common* species have retained effective population sizes close to or greater than 1 000 000 over the past 100 years in all three subregions. Exceptions include southwestern *Ap. hyperantus* which has declined from an effective size around 70 000 to around 2 500 in the past 100 years (Figure 3) and southwestern *G. rhamni* and central *Ag. urticae.* These populations exhibit a 12 year bottleneck from >1 000 000 *Ne* to around 1 300 and a 60 year bottleneck to around 80 000 from 1 000 000 *Ne*, respectively. Most widespread indicator species have also historically had effective population sizes of over 1 000 000 across all subregions. *Anthocharis cardamines* has had the lowest sustained effective population size of the group, around ten thousand individuals, with a recent reduction to 386 in the southeast subregion. Recent effective population sizes were lower in *specialist* species than non-*specialists* (Figure 2B; exact permutation test, *p* = 0.015). 100 years ago, sizes ranged from 10 000 - 65 000, apart from southeast *Cy. semiargus*, which has consistently been < 500 over the past 100 years (Figure 3). However, genomic estimates of effective population sizes can be affected by recent, dramatic changes which wipe away older demographic signals (Santiago et al. 2020), and thus the low historical effective population sizes in this inbred *specialist* population may be an artifact. All populations of the *specialist* species experienced reductions or bottlenecks with partial recoveries within the past 10 - 50 years, with current population sizes ranging from 19 - 2 969 (Figure 3).

**Figure 3.**
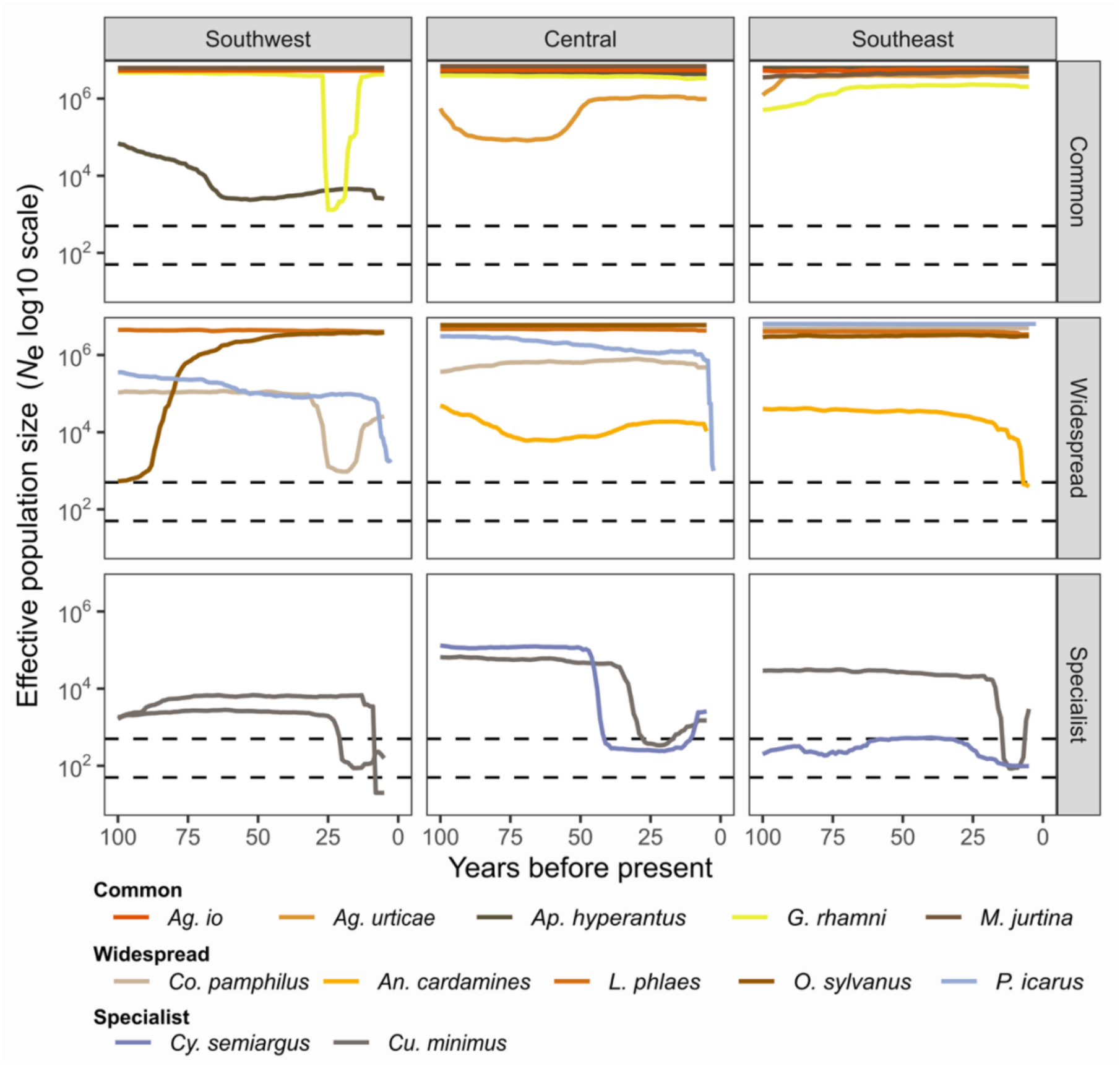
Contemporary effective population size (*N_e_*) trajectories for the past 100 years estimated using the linkage disequilibrium-based method implemented in GONE. Trajectories are estimated per sampled population and are grouped here by species category (*common*, *widespread*, *specialist*) and study subregion (Southwest, Central, Southeast), with trajectories colored by species and plotted with *N_e_* on a logarithmic scale. *Maniola jurtina*, in both the *common* and *widespread* category, is depicted here in the *common* category. The horizontal dashed lines in each panel represent *N_e_* = 500 (upper) and 50 (lower), threshold sizes used for conservation assessments based on this metric in Sweden. Overlapping, flat trajectories at the top of each panel have been staggered slightly for visibility; sizes at the extreme scale are not precise estimates at our sample sizes. A version depicting trajectories going backward in time is available with a matched version of Figure 4 in Figure S5.

**Figure 4.**
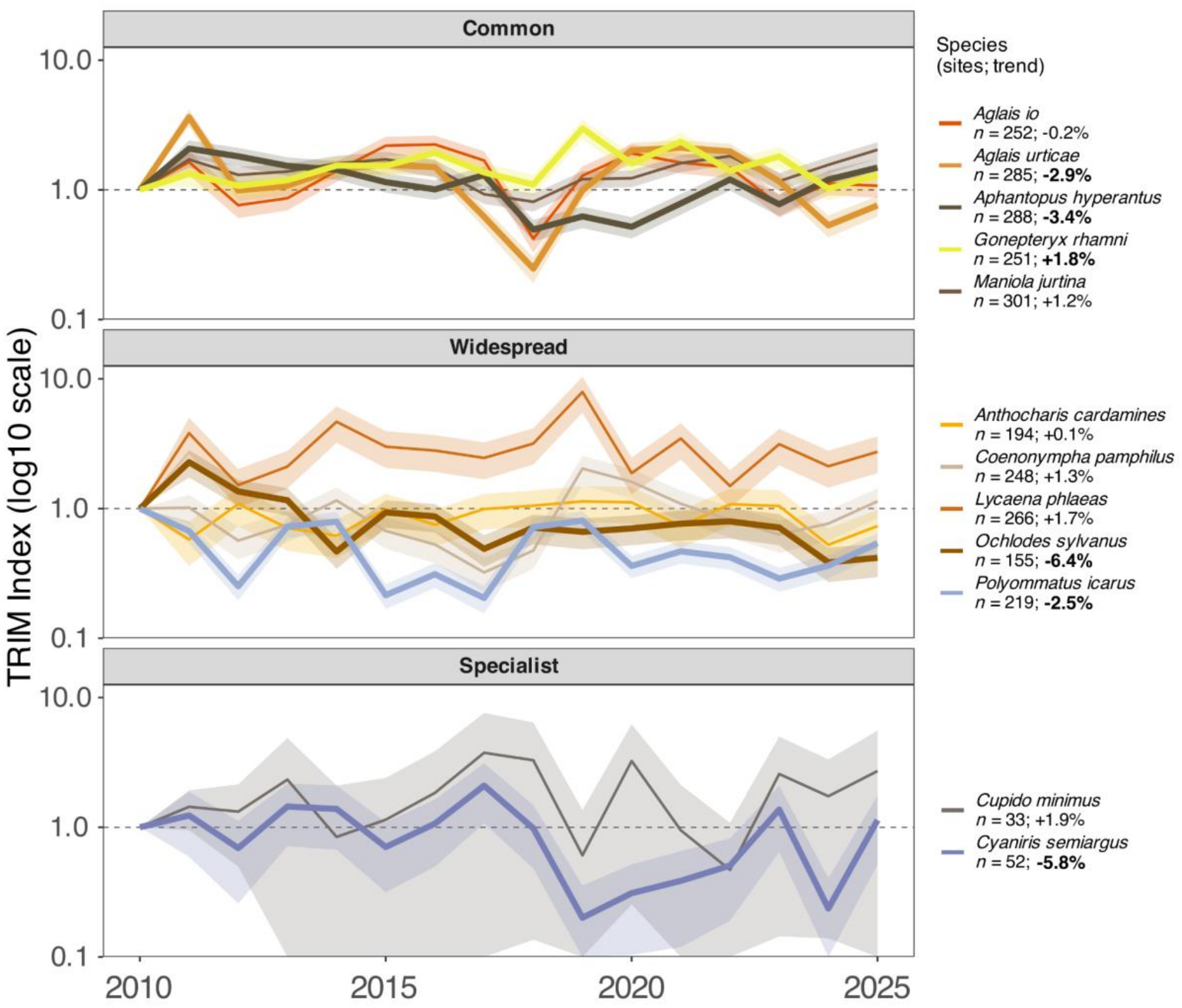
Species abundance trends fit to monitoring data (2010 - 2025) from the province of Skåne using TRIM, depicted on a log scale where 0.1 represents a 10-fold decrease and 10 represents a 10-fold increase in abundance. Species are grouped by category (*common*, *widespread*, *specialist*), with *M. jurtina* included in both *common* and *widespread* categories depicted with the *common* species. Lines represent the fit trend with shaded areas depicting the standard error, colored by species. The number of monitoring sites used to fit the trend, and the overall percent change are given underneath the species name in the legend on the right. Bold lines and trend percents are ones where the fit slope of the trend differs significantly from zero. A version depicting trends going backward in time is available with a matched version of Figure 3 in Figure S5.

### Population trends from monitoring data

Availability of monitoring data varied between the three subregions, with no subregion able to fit TRIM trends from data points within the 20 km buffers for all species (Figure S6; two of 14 fits for southeast, eight of 12 for southwest, ten of 12 for central, and 11 of 12 for the combined). As the central subregion had the most available monitoring data, its signal dominated the combined buffer trends, so we focused on the trends in only the central subregion and the whole province of Skåne. Across Skåne, two *common* (*Ag. urticae*, -2.9%; *Ap. hyperantus*, -3.4%), two *widespread* (*O. sylvanus*, -6.4%; *Po. icarus*, - 2.5%), and one *specialist* species (*Cy. semiargus*, -5.8%) have experienced significant declines in abundance, while one *common* species (*G. rhamni*, +1.8%) has experienced a significant increase. For every species, the direction of the abundance trend was consistent between Skåne and the central buffer, except *An. cardamines*, where trends were not significant at either scale. It was not possible to fit trends for either of the *specialist* species in the central subregion because of the low number of observations. Confidence intervals for Skåne-wide trends in the *specialist* species were larger than for *common* and *widespread* species, and while *Cu. minimus* fits a positive slope (+1.9%), its confidence interval included zero for most of the monitoring period.

## Discussion

Our results suggest that functional connectivity has been affected differently among species, depending on their habitat specialization, following loss of semi-natural grassland habitat (Nilsson et al. 2013). Grassland *specialist* species show stronger genetic differentiation than *common* and *widespread* species at the same spatial scales, lower contemporary effective population sizes, and higher rates of recent inbreeding. These genetic patterns in the *specialist* species appear to be a recent development, as indicated by a contemporary effective population size that is 10 - 100 times lower than in the past few decades in all sampled populations of the *specialist* species. Collectively, these patterns of genetic erosion are consistent with greater isolation of *specialist* butterfly populations following land use change, with gene flow insufficient to prevent inbreeding and loss of genetic diversity that may threaten long term persistence.

The greater genetic erosion observed in *specialist* species is consistent with evidence of greater declines in specialist grassland butterfly abundance in Europe compared to more widespread species (Ekroos et al. 2010; Habel et al. 2016). Specialist species, particularly those with low dispersal rates, are known to be more sensitive to habitat loss (Öckinger et al. 2010), both due to reduced host plant availability and a lower propensity to disperse through the matrix surrounding higher quality habitat patches (Brückmann et al. 2010; Habel et al. 2020; Jambhekar & Isvaran 2022). These traits can limit functional connectivity and increase the risk of inbreeding and genetic erosion in specialists compared to generalists inhabiting the same landscapes. Consistent with this expectation, empirical evidence from several recent studies reports weak spatial genetic structure in fragmented habitats for widespread generalist butterfly species (Dhyani et al. 2026; Nabholz et al. 2026; Wild et al. 2026; Riihimäki et al. 2026), while specialist species tend to show greater genetic differentiation and inbreeding in fragmented landscapes (Collier et al. 2010; Gauthier et al. 2026; Shimizu et al. 2026).

In a recent study based on genetic data from museum specimens, we demonstrate that the relatively high levels of genetic differentiation in *Cy. semiargus* are a recent phenomenon in this landscape (Nolen et al. 2026). Hence, while we cannot rule out long-term stronger population structure in *Cu. minimus* for which we do not have data on historic levels of genetic differentiation, genetic structure and high levels of differentiation are likely a recent phenomenon for this species too. *Cupido minimus* shares similar levels of genetic differentiation, recent inbreeding, and patterns of recent decline in contemporary effective population size with *Cy. semiargus*. An independent line of support for stronger *specialist* species population structure being recent is the lower variance in heterozygosity outside of runs of homozygosity in both *Cy. semiargus* and *Cu. minimus* (Figure S7). If sampled populations had been isolated long-term, with differential levels of genetic drift, heterozygosity would be impacted genome-wide, rather than only in long runs of homozygosity, which are indicative of a recent bottleneck. Importantly, recent isolation and inbreeding are likely to have negative fitness consequences, as *Cy. semiargus* individuals with greater inbreeding coefficients have a greater burden of homozygous, putative weakly deleterious mutations (Nolen et al. 2026). While the fitness effects of these mutations are unknown, fitness data for the butterfly *Melitaea cinxia* suggest that extinction risk is greater in recently declined, isolated populations with lower levels of heterozygosity (Saccheri et al. 1998; DiLeo et al. 2024), a pattern that could be explained by greater homozygosity of deleterious mutations.

Compared to the genomic signals of increased population structure and inbreeding in *specialist* species, population abundance monitoring trends have high uncertainty as records of *specialist* species are available from few monitoring sites compared to *widespread* and *common* species, even at the county-wide scale. Therefore, only *Cy. semiargus* showed a confidently declining abundance trend in Skåne, whereas lack of monitoring data for *Cu. minimus* led to a large uncertainty that included the potential for a strongly declining trend. Monitoring data from 2010 - 2025 highlights that recent local declines in abundance also affect certain *common* and *widespread* species. Of the five species with significant abundance declines in Skåne during the period, three showed a decline in effective population size in at least one subregion. However, we inferred declines in effective population size over the broader, approximately 100-year period for three species that showed no significant declining abundance trend during the monitoring period. These patterns may reflect declines predating the monitoring period or that declines are specific to the sampling subregion. Direct comparisons between trends in effective population size and monitored abundance for a specific subregion of Skåne were rarely possible, because sparse monitoring data from southeast and southwestern Skåne allowed trends to be estimated for only a few species. Our findings therefore underscore that for sparse species that are challenging to monitor, genetic monitoring can help to identify trends that population abundance data alone cannot detect (Webster et al. 2023). Genomic methods also have the potential to uncover trends at a smaller spatial scale compared to monitoring data.

While we observed heightened rates of inbreeding and decades of reduced effective population size in both *specialist* species, their conservation status has only been elevated to ‘Vulnerable’ in the Swedish Red List in 2025 (SLU Artdatabanken 2026), a disparity potentially due to decline preceding the start of abundance monitoring or national declines being lower than regional ones in Skåne. However, to what extent genetic diversity should impact Red List status is debated. Threatened species have lower levels of genetic diversity, but the pattern is generally weak (Schmidt et al. 2023) and a recent large-scale study found that genetic diversity was only weakly related to adaptive potential (Abson et al. 2026). Some have called into question the value of neutral genetic diversity as an indicator for conservation status because of the weak relationship between the two (Teixeira & Huber 2021). Genome-wide genetic diversity is heavily influenced by life-history and other species-specific traits (Romiguier et al. 2014; Ellegren & Galtier 2016), and species-level comparisons are not expected to be a good indicator of threat status (Willi et al. 2022). In butterflies, species variation in genetic diversity is largely negatively associated with body size and positively with genetic map length (Mackintosh et al. 2019), associations that are observable in our species set (e.g. the two *common* species with low levels of heterozygosity have some of the largest body sizes). Our results illustrate that single time point estimates of heterozygosity alone provide a poor indication of threat status, with two of Sweden’s most common species having similar levels to two much rarer *specialist* species, despite no indication of consistently reduced effective population sizes among the *common* species except for *Ap. hyperantus* in a single subregion. Instead, estimates of heterozygosity must be interpreted considering species-specific traits and, ideally, temporal trends in combination with metrics that more closely reflect recent genomic erosion like estimates of runs of homozygosity and contemporary effective population size.

Contemporary effective population size is one of the most frequently suggested indicator metrics of genomic erosion and is adopted by the Convention on Biological Diversity (Hoban et al. 2023, 2024). Sweden has adopted a set of these indicators that include contemporary effective population size with thresholds for ‘Warning’ and ‘Alarm’ statuses set at 500 and 50 (Johannesson & Laikre 2020; Andersson et al. 2022). We find that all sampled populations of *specialist* species have experienced trends in effective population size crossing below 500 at some point in recent decades, placing them in the ‘Warning’ category of the indicator in Sweden. In the central subregion, populations of both specialist species have rebounded somewhat above this indicator but remain below historic effective population sizes. One of the sampled populations of *Cu. minimus* in the southwest is the only one to have a contemporary effective population size below 50, placing this population in the ‘Alarm’ category of the indicator in Sweden. This contrasts with the *common* and *widespread* species, which rarely have estimated contemporary effective population sizes below 10 000, with the exception of *An. cardamines*, which has consistently fluctuated around this size with one population declining below 500 in recent years, and the southwest population of *Ap. hyperantus*. This stark difference between the two groups is consistent with the indications of genetic erosion given by estimates of *F_RoH_* in these populations. Contemporary effective population size is thus a relevant single sampling event option for identifying species at risk. With geographically stratified estimates, this metric can even help identify specific localities where grassland species may be experiencing genetic erosion. In combination with *F_RoH_*, which has the advantage of being possible to estimate from a single individual per site (though the expectation of high variance in *F_RoH_* within a population must be considered), genetic estimates of contemporary effective population size hold promise to uncover species at risk not captured by population abundance-based monitoring.

Interestingly, the relatively low contemporary effective population size of *Ap. hyperantus* in the southwest is highly distinct from the other two sampled populations, which are estimated at near 5 000 000. While our low sample sizes for a linkage disequilibrium-based estimate of *N_e_* mean that we cannot make precise estimates, especially of very large populations (Santiago et al. 2020), such a substantial difference with similar input data suggests there is at least a differential demographic trend for the southwest population. *Aphantopus hyperantus* shows elevated *F*_ST_ between the southwest and the other two populations, as well as higher inbreeding coefficients in the southwest population. This level of inbreeding is the highest across all *common* and *widespread* species, indicating that isolation in some subregions may result in genetic erosion even in common species. The sampled locality in southwestern Skåne is on a small peninsula (Falsterbo), with a large proportion of the landscape in its direct proximity being arable land.

Contemporary *N_e_* in the southwest subregion for *widespread* species has generally fluctuated to a greater extent compared to other subregions where the same species are sampled, though generally population sizes rebound to 10 000 or greater. These findings may indicate that the Falsterbo locality is more susceptible to isolation, potentially due to its geographic characteristics or to the presence/timing of emergence of land use barriers. Notably, the southwestern part of Skåne, although not on the peninsula of Falsterbo, is where we find the lowest contemporary *N_e_* in *Cu. minimus*. Generally, abundance monitoring data suggested similar or stronger declines for the southwestern subregion for *widespread* species when trends could be fit, supporting the area as more impacted by declines. However, monitoring data available was not sufficient for fitting reliable trends for all species, including the *specialist* species at all but the largest scale. Our findings thus highlight that localized estimation of contemporary *N_e_* can identify landscapes in need of habitat restoration to maintain functional connectivity to reduce the probability of extinction of specialist species from local communities.

In conclusion, we show how genomic data complements abundance monitoring in assessing species regional threat status, both through identification of genomic erosion and through providing longer term and localized estimates of demographic trends. Using these methods, we identify declines in effective population size and inbreeding in specialist grassland butterflies in an agricultural landscape in southern Sweden. While widespread species appear largely stable, some populations show elevated genetic differentiation, often coupled with greater fluctuations in contemporary population size. These patterns may indicate that even widespread, well dispersing semi-natural grassland species may face reduced gene flow or recolonization rates in habitat that is isolated geographically or by intensive agricultural land use. Jointly, our results highlight the importance of maintenance of gene flow in grassland insect metapopulations, as reductions in genetic diversity can fuel local extinctions that cascade up to the community level. This work highlights that genetic monitoring of contemporary *Ne* and runs of homozygosity can provide a critical complement to abundance-based monitoring data, as they can identify species and localities where genetic erosion poses a threat to long-term persistence.

## Acknowledgements

We thank Melinda Eberhagen, Patrycja Jamelska, Ana Sofía Torres Lara, Ulrika Samnegård, Kalle Tunström, and Rachel Steward for assistance with field work and providing samples, and Niclas Gyllenstrand and the Centre for Genetic Identification, Swedish Museum of Natural History, for extracting and sequencing the *Aglais urticae* individuals. We would like to thank Project Psyche and the Darwin Tree of Life project for generating and providing the reference genomes that made these analyses possible. We acknowledge support from the National Genomics Infrastructure in Genomics Production Stockholm funded by Science for Life Laboratory, the Knut and Alice Wallenberg Foundation and the Swedish Research Council. Computational resources were provided by the National Academic Infrastructure for Supercomputing in Sweden (NAISS) and the Swedish National Infrastructure for Computing (SNIC) at UPPMAX partially funded by the Swedish Research Council through grant agreements no. 2022-06725 and no. 2018-05973. This work was supported by the Strategic Research Area “Biodiversity and Ecosystem services in a Changing Climate” (BECC) funded by the Swedish government, the Foundation Oscar och Lili Lamms Minne, and the Swedish Research Council for Sustainable Development (grant 2021-01163) to AR and the Jörgen Lindström’s Foundation to ZJN.

## Author Contributions

**Zachary J. Nolen**: Conceptualization, Methodology, Formal analysis, Investigation, Writing – original draft, Visualization, Software, Funding acquisition. **Isolde van Riemsdijk**: Formal analysis, Investigation, Writing - original draft, Visualization, Software, Resources. **Magne Friberg**: Methodology, Writing - review & editing; **Maj Rundlöf**: Methodology, Writing - review & editing; **Lars Pettersson**: Formal analysis, Methodology, Resources, Visualization, Writing - review & editing; **Anna Runemark**: Conceptualization, Methodology, Writing – original draft, Supervision, Funding acquisition.

## Data availability statement

The genetic data that support these findings will be made available upon publication at NCBI/ENA in BioProject PRJNA1583242. Bioinformatic workflow configurations, extensions, and scripts specific to this study are available at https://github.com/zjnolen/grassland-butterfly-genomic-indicators. The monitoring data used to estimate abundance trends is available at https://www.gbif.org/dataset/be77e203-486c-4651-91b9-8347968b728c.

## AI usage statement

AI coding assistance was used with guidance from the authors to prepare plotting scripts for Figure 4 and Figure S5 using GitHub Copilot Fusion. We verified and edited the scripts to ensure proper functionality before plotting the figures. We used a locally run language model (Qwen4-35B-A3B) to suggest improvements in grammar and consistency on the final draft.

We reviewed all suggestions individually and adopted them manually at our discretion, verifying the revised text for accuracy. AI use did not affect our results or conclusions.

## Literature cited

1. Abson KL, Zijmers L, Mittell EA, Young EA, Postma E, Eyre-Walker A, Hadfield JD. 2026. Nucleotide diversity is a poor predictor of short-term adaptive potential. Proceedings of the National Academy of Sciences 123:e2536181123.

2. Andersson A, Karlsson S, Ryman N, Laikre L. 2022. Monitoring genetic diversity with new indicators applied to an alpine freshwater top predator. Molecular Ecology 31:6422– 6439.

3. Aune S, Bryn A, Hovstad KA. 2018. Loss of semi-natural grassland in a boreal landscape: impacts of agricultural intensification and abandonment. Journal of Land Use Science 13:375–390. Taylor & Francis.

4. Barrett RDH, Schluter D. 2008. Adaptation from standing genetic variation. Trends in Ecology & Evolution 23:38–44.

5. Bertorelle G, Raffini F, Bosse M, Bortoluzzi C, Iannucci A, Trucchi E, Morales HE, van Oosterhout C. 2022. Genetic load: genomic estimates and applications in non-model animals. Nature Reviews Genetics **23**:492–503. Nature Publishing Group.

6. Bhatia G, Patterson N, Sankararaman S, Price AL. 2013. Estimating and interpreting FST: The impact of rare variants. Genome Research 23:1514–1521. Cold Spring Harbor Lab.

7. Bisschop G, Ebdon S, Lohse K, Vila R, Darwin Tree of Life Barcoding collective, Wellcome Sanger Institute Tree of Life programme, Wellcome Sanger Institute Scientific Operations: DNA Pipelines collective, Tree of Life Core Informatics collective, Darwin Tree of Life Consortium. 2021. The genome sequence of the small tortoiseshell butterfly, *Aglais urticae* (Linnaeus, 1758) [version 1; peer review: 1 approved, 1 approved with reservations]. Wellcome Open Research **6**. Available from https://wellcomeopenresearch.org/articles/6-233/v1.

8. Bogaart P, van der Loo M, Pannekoek J. 2020. Package ‘rtrim.’ Trends and Indices for Monitoring Data.

9. Booy G, Hendriks RJJ, Smulders MJM, Van Groenendael JM, Vosman B. 2000. Genetic Diversity and the Survival of Populations. Plant Biology 2:379–395. Georg Thieme Verlag Stuttgart ·New York.

10. Broad Institute. 2019. Picard toolkit. Broad Institute, GitHub Repository. Available from https://broadinstitute.github.io/picard/.

11. Brückmann SV, Krauss J, Steffan-Dewenter I. 2010. Butterfly and plant specialists suffer from reduced connectivity in fragmented landscapes. Journal of Applied Ecology 47:799–809.

12. Carson R. 1962. Silent Spring. Houghton Mifflin Harcourt.

13. Chen S, Zhou Y, Chen Y, Gu J. 2018. fastp: an ultra-fast all-in-one FASTQ preprocessor. Bioinformatics 34:i884–i890.

14. Clough Y et al. 2014. Density of insect-pollinated grassland plants decreases with increasing surrounding land-use intensity. Ecology Letters 17:1168–1177.

15. Collier N, Gardner M, Adams M, McMahon CR, Benkendorff K, Mackay DA. 2010. Contemporary habitat loss reduces genetic diversity in an ecologically specialized butterfly. Journal of Biogeography **37**:1277–1287. John Wiley & Sons, Ltd.

16. Danecek P et al. 2021. Twelve years of SAMtools and BCFtools. GigaScience 10. Available from 10.1093/gigascience/giab008.

17. Dhyani P, Deppe F, Fischer K. 2026. Panmixia in a Widespread Butterfly: High Dispersal and Ecological Generalism Buffer Against Landscape Fragmentation. Ecology and Evolution 16:e74318.

18. DiLeo MF, Nair A, Kardos M, Husby A, Saastamoinen M. 2024. Demography and environment modulate the effects of genetic diversity on extinction risk in a butterfly metapopulation. Proceedings of the National Academy of Sciences 121:e2309455121.

19. Dirzo R, Young HS, Galetti M, Ceballos G, Isaac NJB, Collen B. 2014. Defaunation in the Anthropocene. Science 345:401–406.

20. Ebdon S, Bisschop G, Lohse K, Saccheri I, Davies J, Wellcome Sanger Institute Tree of Life programme, Wellcome Sanger Institute Scientific Operations: DNA Pipelines collective, Tree of Life Core Informatics collective, Darwin Tree of Life Consortium. 2022. The genome sequence of the orange-tip butterfly, *Anthocharis cardamines* (Linnaeus, 1758) [version 1; peer review: 2 approved]. Wellcome Open Research **7**. Available from https://wellcomeopenresearch.org/articles/7-260/v1.

21. Edwards CB et al. 2025. Rapid butterfly declines across the United States during the 21st century. Science 387:1090–1094. American Association for the Advancement of Science.

22. Ekroos J, Heliölä J, Kuussaari M. 2010. Homogenization of lepidopteran communities in intensively cultivated agricultural landscapes. Journal of Applied Ecology 47:459– 467.

23. Ellegren H, Galtier N. 2016. Determinants of genetic diversity. Nature Reviews Genetics 17:422–433. Nature Publishing Group.

24. Eriksson O, Cousins SAO, Bruun HH. 2002. Land-use history and fragmentation of traditionally managed grasslands in Scandinavia. Journal of Vegetation Science 13:743–748.

25. Fagan WF, Holmes EE. 2006. Quantifying the extinction vortex. Ecology Letters 9:51–60.

26. Fox EA, Wright AE, Fumagalli M, Vieira FG. 2019. ngsLD: evaluating linkage disequilibrium using genotype likelihoods. Bioinformatics 35:3855–3856.

27. Garcia-Erill G, Albrechtsen A. 2020. Evaluation of model fit of inferred admixture proportions. Molecular Ecology Resources 20:936–949.

28. Gargiulo R, Budde KB, Heuertz M. 2025. Mind the lag: understanding genetic extinction debt for conservation. Trends in Ecology & Evolution 40:228–237.

29. Gauthier J, Sueur A, Pitteloud C, Clément R, Bilat J, Alvarez N, Gorius N, Danancher D. 2026. Conservation strategy insights for three protected Phengaris butterflies combining population genomics and landscape analyses. Insect Conservation and Diversity 19:172–184.

30. Gilpin ME, Soulé ME. 1986. Minimum viable populations: Processes of species extinction. Pages 19–34 Conservation Biology: The Science of Scarcity and Diversity. Sinauer Associates, Sunderland, Massachusetts.

31. Habel JC, Segerer A, Ulrich W, Torchyk O, Weisser WW, Schmitt T. 2016. Butterfly community shifts over two centuries. Conservation Biology 30:754–762.

32. Habel JC, Ulrich W, Schmitt T. 2020. Butterflies in corridors: quality matters for specialists. Insect Conservation and Diversity 13:91–98.

33. Hallmann CA et al. 2017. More than 75 percent decline over 27 years in total flying insect biomass in protected areas. PLOS ONE 12:e0185809. Public Library of Science.

34. Hanghøj K, Moltke I, Andersen PA, Manica A, Korneliussen TS. 2019. Fast and accurate relatedness estimation from high-throughput sequencing data in the presence of inbreeding. GigaScience 8:giz034.

35. Hanski I. 1999. Habitat Connectivity, Habitat Continuity, and Metapopulations in Dynamic Landscapes. Oikos 87:209–219. [Nordic Society Oikos, Wiley].

36. Hoban S et al. 2021. Global Commitments to Conserving and Monitoring Genetic Diversity Are Now Necessary and Feasible. BioScience 71:964–976.

37. Hoban S et al. 2023. Monitoring status and trends in genetic diversity for the Convention on Biological Diversity: An ongoing assessment of genetic indicators in nine countries. Conservation Letters 16:e12953.

38. Hoban S et al. 2024. Too simple, too complex, or just right? Advantages, challenges, and guidance for indicators of genetic diversity. BioScience 74:269–280.

39. Hudson RR, Slatkin M, Maddison WP. 1992. Estimation of levels of gene flow from DNA sequence data. Genetics 132:583–589.

40. Jambhekar R, Isvaran K. 2022. Habitat specialisation and matrix resistance predict responses of butterfly populations to landscape features in tropical grassland–forest complexes. Oecologia 199:513–525.

41. Johannesson K, Laikre L. 2020. Monitoring of genetic diversity in environmental monitoring. Report to the Swedish Agency for Marine and Water Management (dnr. HaV 3642–2018, 3643-2018).

42. Jun G, Wing MK, Abecasis GR, Kang HM. 2015. An efficient and scalable analysis framework for variant extraction and refinement from population-scale DNA sequence data. Genome Research 25:918–925. Cold Spring Harbor Lab.

43. Korneliussen TS, Albrechtsen A, Nielsen R. 2014. ANGSD: Analysis of Next Generation Sequencing Data. BMC Bioinformatics 15:1–13. BioMed Central.

44. Li H. 2013, May 26. Aligning sequence reads, clone sequences and assembly contigs with BWA-MEM. arXiv. Available from http://arxiv.org/abs/1303.3997 (accessed April 2, 2023).

45. Liu X, Milesi E, Fontsere C, Owens HL, Heinsohn R, Gilbert MTP, Crates R, Nogués-Bravo D, Morales HE. 2025. Time-lagged genomic erosion and future environmental risks in a bird on the brink of extinction. Proceedings of the Royal Society B: Biological Sciences 292:20242480. Royal Society.

46. Lohse K, Hayward A, Laetsch D, Marques V, Vila R, Tyler-Smith C, Wellcome Sanger Institute Tree of Life programme, Wellcome Sanger Institute Scientific Operations: DNA Pipelines collective, Tree of Life Core Informatics collective, Darwin Tree of Life Consortium. 2023a. The genome sequence of the Mazarine Blue, *Cyaniris semiargus* (Rottemburg, 1775) [version 1; peer review: 2 approved]. Wellcome Open Research **8**.

47. Lohse K, Hayward A, Vila R, Wellcome Sanger Institute Tree of Life programme, Wellcome Sanger Institute Scientific Operations: DNA Pipelines collective, Tree of Life Core Informatics collective, Carvalho A, Kawahara A, Darwin Tree of Life Consortium. 2023b. The genome sequence of the Large Skipper, *Ochlodes sylvanus*, (Esper, 1777) [version 1; peer review: 3 approved]. Wellcome Open Research **8**. Available from https://wellcomeopenresearch.org/articles/8-75/v1.

48. Lohse K, Laetsch D, Vila R, Darwin Tree of Life Barcoding collective, Wellcome Sanger Institute Tree of Life programme, Wellcome Sanger Institute Scientific Operations: DNA Pipelines collective, Tree of Life Core Informatics collective, Darwin Tree of Life Consortium. 2021a. The genome sequence of the small copper, *Lycaena phlaeas* (Linnaeus, 1760) [version 1; peer review: 2 approved with reservations]. Wellcome Open Research **6**. Available from https://wellcomeopenresearch.org/articles/6-294/v1.

49. Lohse K, Mackintosh A, Vila R, Darwin Tree of Life Barcoding collective, Wellcome Sanger Institute Tree of Life programme, Wellcome Sanger Institute Scientific Operations: DNA Pipelines collective, Tree of Life Core Informatics collective, Darwin Tree of Life Consortium. 2021b. The genome sequence of the European peacock butterfly, *Aglais io* (Linnaeus, 1758) [version 1; peer review: 3 approved]. Wellcome Open Research **6**. Available from https://wellcomeopenresearch.org/articles/6-258/v1.

50. Lohse K, Weir J, Darwin Tree of Life Barcoding collective, Wellcome Sanger Institute Tree of Life programme, Wellcome Sanger Institute Scientific Operations: DNA Pipelines collective, Tree of Life Core Informatics collective, Darwin Tree of Life Consortium. 2021c. The genome sequence of the meadow brown, *Maniola ju*rtina (Linnaeus, 1758) [version 1; peer review: 2 approved, 1 approved with reservations]. Wellcome Open Research **6**. Available from https://wellcomeopenresearch.org/articles/6-296/v1.

51. Lohse K, Wellcome Sanger Institute Tree of Life programme, Wellcome Sanger Institute Scientific Operations: DNA Pipelines collective, Tree of Life Core Informatics collective, Vila R, Darwin Tree of Life Consortium. 2023c. The genome sequence of the Common Blue, *Polyommatus icarus* (Rottemburg, 1775) [version 1; peer review: 1 approved]. Wellcome Open Research **8**.

52. Mackintosh A, Laetsch DR, Hayward A, Charlesworth B, Waterfall M, Vila R, Lohse K. 2019. The determinants of genetic diversity in butterflies. Nature Communications **10**:3466. Nature Publishing Group.

53. Markert JA, Champlin DM, Gutjahr-Gobell R, Grear JS, Kuhn A, McGreevy TJ, Roth A, Bagley MJ, Nacci DE. 2010. Population genetic diversity and fitness in multiple environments. BMC Evolutionary Biology 10:1–13. BioMed Central.

54. Mathur S, DeWoody JA. 2021. Genetic load has potential in large populations but is realized in small inbred populations. Evolutionary Applications 14:1540–1557.

55. McQuillan R et al. 2008. Runs of Homozygosity in European Populations. The American Journal of Human Genetics 83:359–372.

56. Mead D et al. 2021. The genome sequence of the ringlet, *Aphantopus hyperantus* Linnaeus 1758 [version 1; peer review: 2 approved with reservations]. Wellcome Open Research **6**. Available from https://wellcomeopenresearch.org/articles/6-165/v1.

57. Mölder F et al. 2021. Sustainable data analysis with Snakemake [version 2; peer review: 2 approved]. F1000Research **10**.

58. Nabholz B, Reboud EL, Lafon BJ, Cotton AM, Partridge MG, Collins NM, Condamine FL. 2026. Endemic but not eroded: Genomic distinctiveness and conservation genomics of the British swallowtail butterfly (Papilio machaon britannicus). Insect Conservation and Diversity 19:1260–1274.

59. Narasimhan V, Danecek P, Scally A, Xue Y, Tyler-Smith C, Durbin R. 2016. BCFtools/RoH: a hidden Markov model approach for detecting autozygosity from next-generation sequencing data. Bioinformatics 32:1749–1751.

60. Nilsson SG, Franzén M, Pettersson L. 2013. Land-use changes, farm management and the decline of butterflies associated with semi-natural grasslands in southern Sweden. Nature Conservation **6**:31–48. Pensoft Publishers.

61. Nolen ZJ. 2025. PopGLen—a Snakemake pipeline for performing population genomic analyses using genotype likelihood-based methods. Bioinformatics 41:btaf105.

62. Nolen ZJ, Jamelska P, Torres Lara AS, Wahlberg N, Runemark A. 2026. Species-specific Loss of Genetic Diversity and Inbreeding Following Agricultural Intensification. Genome Biology and Evolution 18:evag235. Oxford Academic.

63. Nolen ZJ, Rundlöf M, Runemark A. 2024. Species-specific erosion of genetic diversity in grassland butterflies depends on landscape land cover. Biological Conservation 296:110694.

64. Novo I, Ordás P, Moraga N, Santiago E, Quesada H, Caballero A. 2023. Impact of population structure in the estimation of recent historical effective population size by the software GONE. Genetics Selection Evolution 55:86.

65. Öckinger E et al. 2010. Life-history traits predict species responses to habitat area and isolation: a cross-continental synthesis: Habitat fragmentation and life-history traits. Ecology Letters 13:969–979.

66. Pannekoek J. 2001. TRIM 3 manual (trends & indices for monitoring data). http://www.ebcc.info/trim.html. Statistics Netherlands.

67. Pečnerová P et al. 2021. High genetic diversity and low differentiation reflect the ecological versatility of the African leopard. Current Biology 31:1862–1871.e5.

68. Pettersson LB. 2026. Swedish Butterfly Monitoring Scheme (SeBMS)DOI: 10.15468/othndo. Available from https://www.gbif.org/dataset/be77e203-486c-4651-91b9-8347968b728c (accessed December 22, 2026).

69. Pettersson LB, Arnberg H. 2026. Svensk Dagfjärilsövervakning, Årsrapport 2025. Department of Biology, Lund University.

70. Pettersson LB, Arnberg H, Mellbrand K. 2022. Svensk Dagfjärilsövervakning, årsrapport för 2020. Biologiska institutionen, Lunds universitet, Lund. Available from https://www.dagfjarilar.lu.se/sites/default/files/public/pdf/sebms_2020.pdf (accessed April 2, 2025).

71. Prangel E et al. 2024. Restoration of semi-natural grasslands boosts biodiversity and re-creates hotspots for ecosystem services. Agriculture, Ecosystems & Environment 374:109139.

72. Quinlan AR, Hall IM. 2010. BEDTools: a flexible suite of utilities for comparing genomic features. Bioinformatics 26:841–842.

73. Raven PH, Wagner DL. 2021. Agricultural intensification and climate change are rapidly decreasing insect biodiversity. Proceedings of the National Academy of Sciences 118:e2002548117.

74. Riihimäki U, Guilbault E, Trachsel R, Bilde T, Heliölä J, Saastamoinen M. 2026. Local habitats matter most: scale- and species-dependent drivers of butterfly communities in agroecosystems. Landscape Ecology 41:198.

75. Romiguier J et al. 2014. Comparative population genomics in animals uncovers the determinants of genetic diversity. Nature 515:261–263.

76. Saccheri I, Kuussaari M, Kankare M, Vikman P, Fortelius W, Hanski I. 1998. Inbreeding and extinction in a butterfly metapopulation. Nature **392**:491–494. Nature Publishing Group.

77. Santiago E, Novo I, Pardiñas AF, Saura M, Wang J, Caballero A. 2020. Recent Demographic History Inferred by High-Resolution Analysis of Linkage Disequilibrium. Molecular Biology and Evolution 37:3642–3653.

78. Schmidt C, Hoban S, Hunter M, Paz-Vinas I, Garroway CJ. 2023. Genetic diversity and IUCN Red List status. Conservation Biology 37:e14064.

79. Seibold S et al. 2019. Arthropod decline in grasslands and forests is associated with landscape-level drivers. Nature 574:671–674. Nature Publishing Group.

80. Shimizu D, Kinoshita G, Yamazaki Y. 2026. Connectivity pathways and temporal context underlying genetic differentiation in the endangered alpine butterfly Colias palaeno. Conservation Genetics 27:113.

81. Shipley JR et al. 2024. Agricultural practices and biodiversity: Conservation policies for semi-natural grasslands in Europe. Current Biology 34:R753–R761. Elsevier.

82. Skotte L, Korneliussen TS, Albrechtsen A. 2013. Estimating Individual Admixture Proportions from Next Generation Sequencing Data. Genetics 195:693–702.

83. SLU Artdatabanken. 2026. Rödlistade arter i Sverige 2025. SLU Swedish Species Information Centre, Swedish University of Agricultural Sciences. Available from https://res.slu.se/id/publ/130919 (accessed December 22, 2026).

84. Teixeira JC, Huber CD. 2021. The inflated significance of neutral genetic diversity in conservation genetics. Proceedings of the National Academy of Sciences 118:e2015096118.

85. Thomas JA. 2005. Monitoring change in the abundance and distribution of insects using butterflies and other indicator groups. Philosophical Transactions of the Royal Society B: Biological Sciences 360:339–357.

86. van der Auwera GA, O’Connor BD. 2020. Genomics in the Cloud: Using Docker, GATK, and WDL in Terra. O’Reilly Media, Inc.

87. van Klink R, Bowler DE, Gongalsky KB, Swengel AB, Gentile A, Chase JM. 2020. Meta-analysis reveals declines in terrestrial but increases in freshwater insect abundances. Science 368:417–420. American Association for the Advancement of Science.

88. van Swaay CAM et al. 2026. EU Grassland Butterfly Index 1991-2025 Technical reportDOI: 10.5281/zenodo.24595949. Butterfly Conservation Europe & EMBRACE/eBMS (www.butterfly-monitoring.net) & Vlinderstichting report VS2026.043. Available from https://zenodo.org/records/24595949 (accessed December 22, 2026).

89. van Swaay CAM, Nowicki P, Settele J, van Strien AJ. 2008. Butterfly monitoring in Europe: methods, applications and perspectives. Biodiversity and Conservation 17:3455– 3469.

90. Vieira FG. 2023, December 20. fgvieira/prune_graph. Available from https://github.com/fgvieira/prune_graph (accessed September 24, 2024).

91. Vila R et al. 2025. The genome sequence of the Pearly Heath, Coenonympha arcania Linnaeus, 1761 (Lepidoptera: Nymphalidae). Wellcome Open Research **10**:364.

92. Wagner DL, Grames EM, Forister ML, Berenbaum MR, Stopak D. 2021. Insect decline in the Anthropocene: Death by a thousand cuts. Proceedings of the National Academy of Sciences 118:e2023989118.

93. Waples RK, Albrechtsen A, Moltke I. 2019. Allele frequency-free inference of close familial relationships from genotypes or low-depth sequencing data. Molecular Ecology 28:35–48.

94. Webster MT, Beaurepaire A, Neumann P, Stolle E. 2023. Population Genomics for Insect Conservation. Annual Review of Animal Biosciences 11:115–140.

95. Wild C, Kahnt B, Hopfenmüller S, Wild BS, Schwarz C, Fumy F, Paxton RJ, Fartmann T, Theodorou P. 2026. Edge-Rich Landscapes Promote Genetic Diversity While Arable Land Restricts It: Landscape-Genomic Patterns Across Three Insect Species in an Agriculture-Dominated Grassland Mosaic. Evolutionary Applications 19:e70326.

96. Willi Y, Kristensen TN, Sgrò CM, Weeks AR, Ørsted M, Hoffmann AA. 2022. Conservation genetics as a management tool: The five best-supported paradigms to assist the management of threatened species. Proceedings of the National Academy of Sciences 119:e2105076119.

97. Wright CJ et al. 2025. Project Psyche: reference genomes for all Lepidoptera in Europe. Trends in Ecology & Evolution 40:1234–1250. Elsevier.

98. Yang LH, Gratton C. 2014. Insects as drivers of ecosystem processes. Current Opinion in Insect Science 2:26–32.

