## Supplementary figures for "Genomic indicators link habitat specialization to population isolation and inbreeding in butterflies"

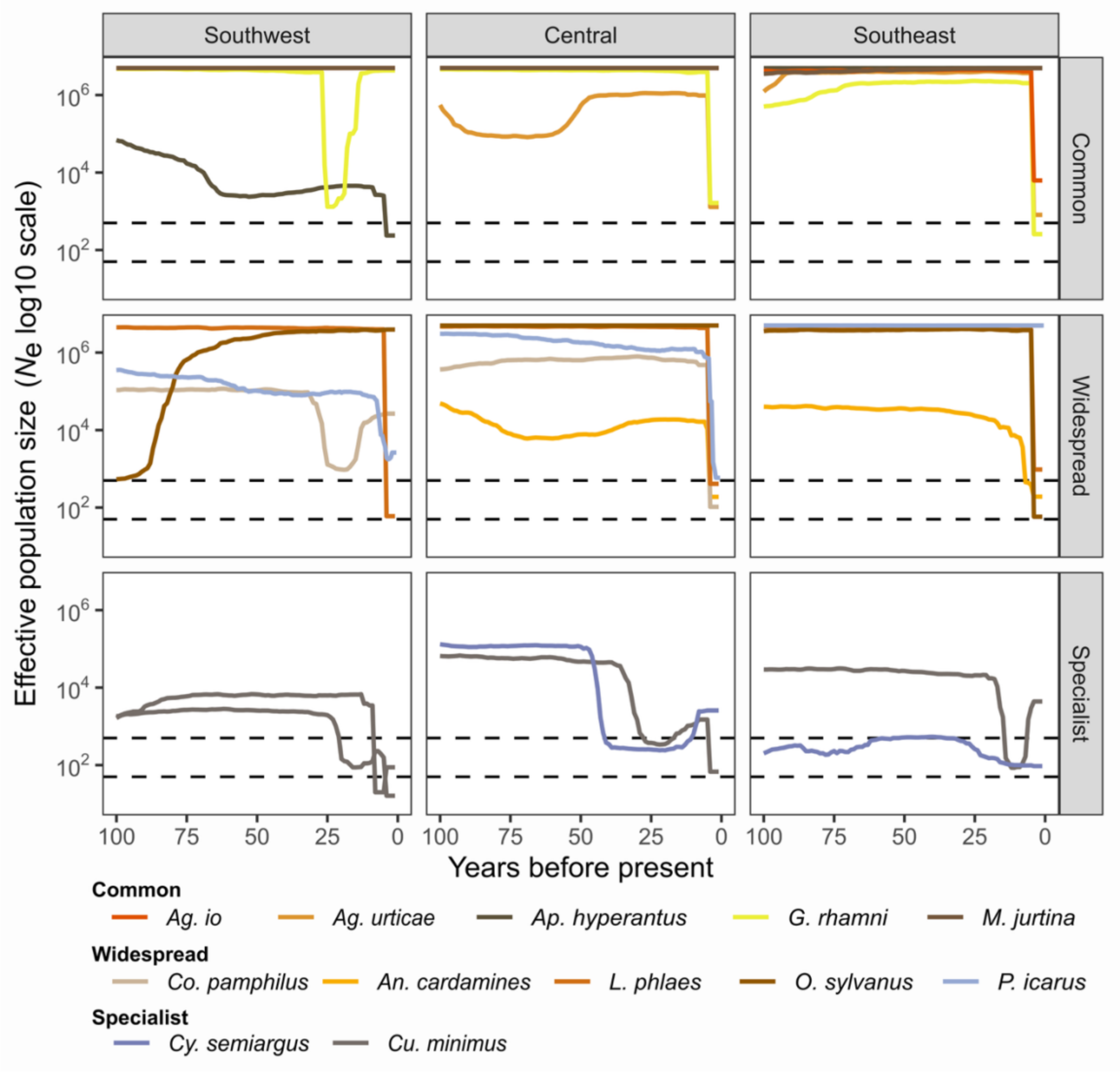


**Figure S1. Sharp drops in Ne in the most recent 4 generations occurring frequently in GONE analyses.** Here, trajectories of effective population sizes are depicted as in Figure 3, but with the most recent four generations included. Frequently, the effective population size estimates of the most recent four generations of GONE analyses would differ dramatically from the estimates of the fifth and earlier generations. This was most common in species with consistently very large (>100 000) effective sizes over the past 100 years. Such jumps are consistent with artifacts from small sample sizes or estimating trajectories in populations with genetic substructure (Santiago et al. 2020). However, our population genetic structure analyses did not suggest further genetic substructuring of any groupings the GONE analyses were performed on. As these were almost always changes in size in a downward direction, we excluded them from the main results to provide more conservative estimates of genomic erosion.

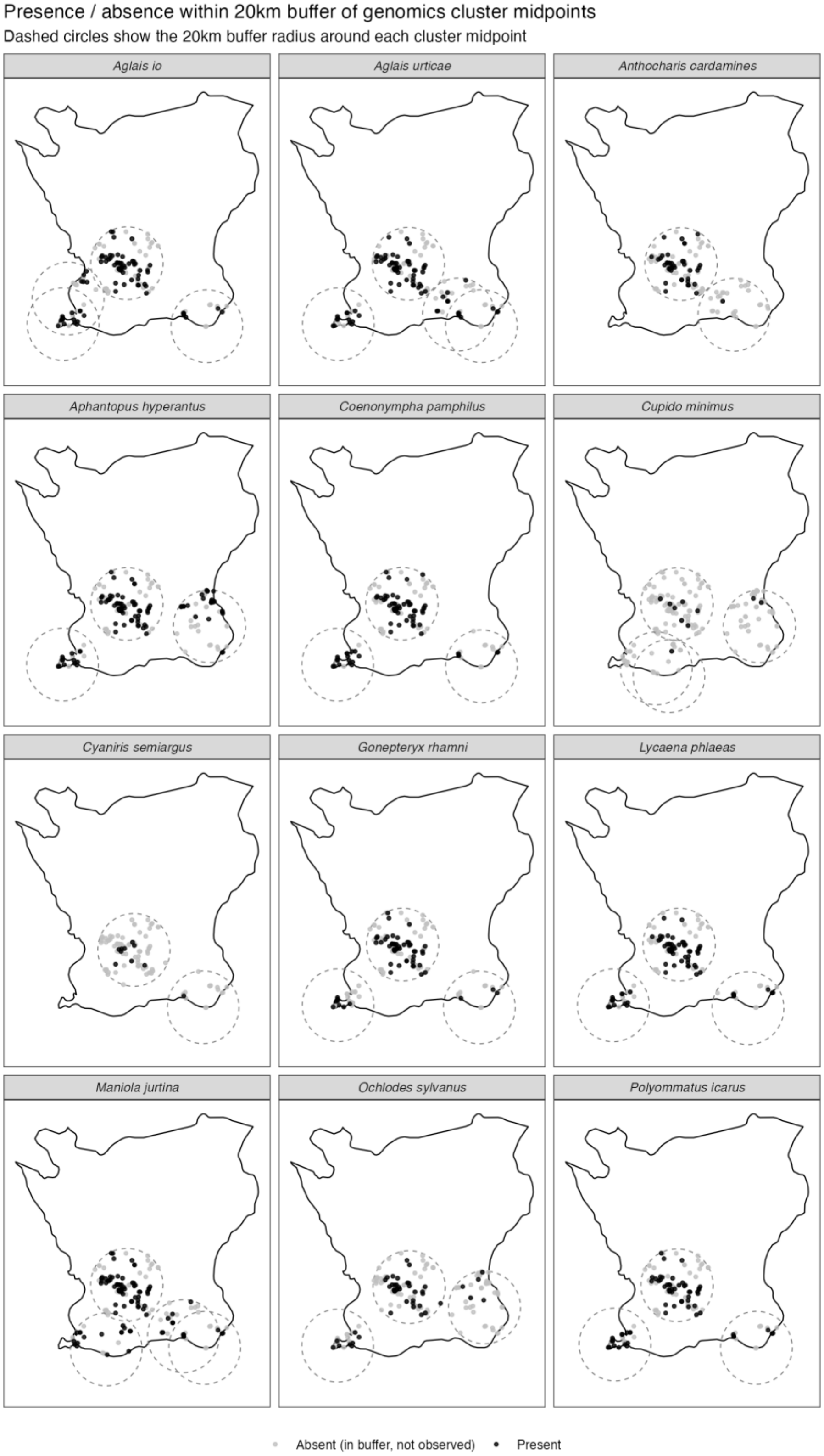


**Figure S2.** Monitoring sites within 20 km buffers surrounding sampling sites (dashed circles) where focal species were present (black points) or absent (gray points) in the 16-year monitoring period (2010 - 2025). Monitoring sites and buffers are depicted over an outline of the county of Skåne.

*Aglais io*

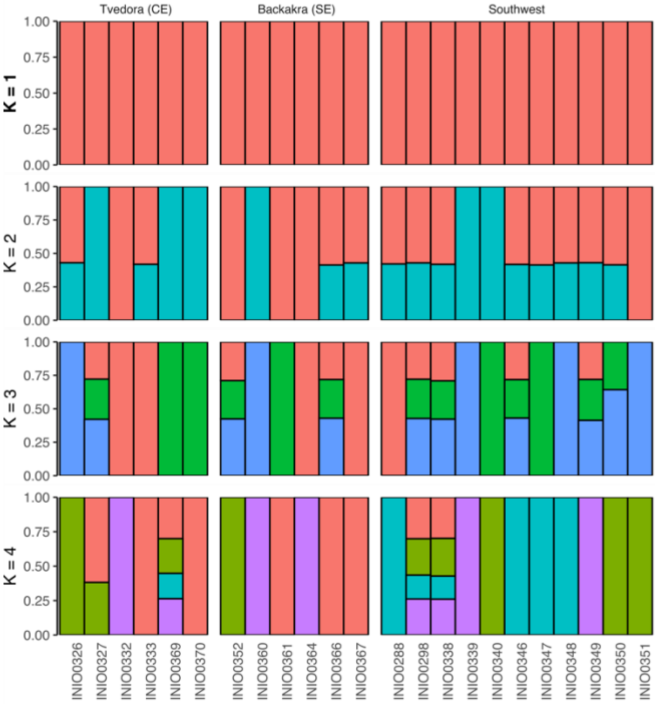


*Aglais urticae*

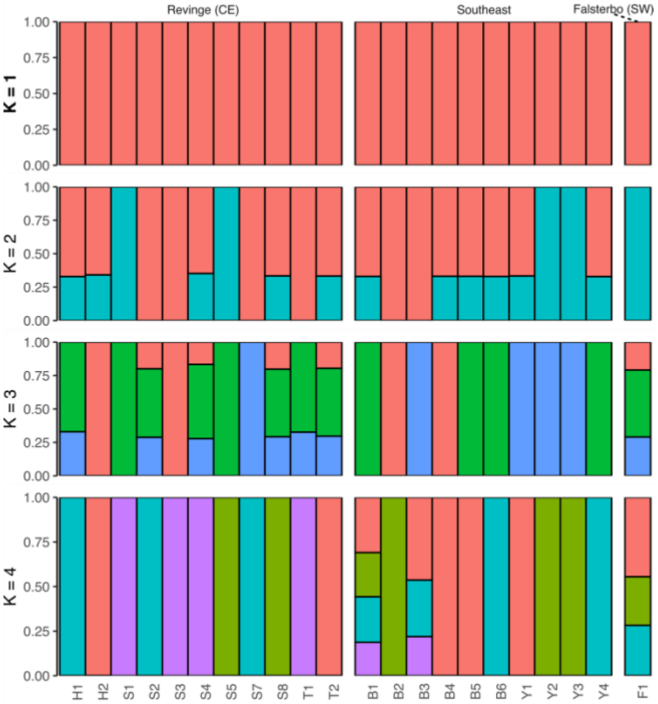


*Anthocharis cardamines*

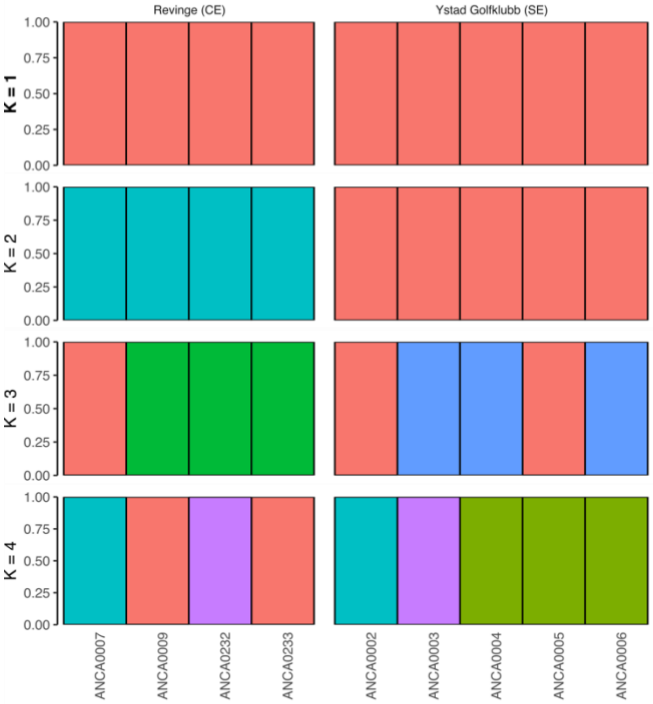


*Aphantopus hyperantus*

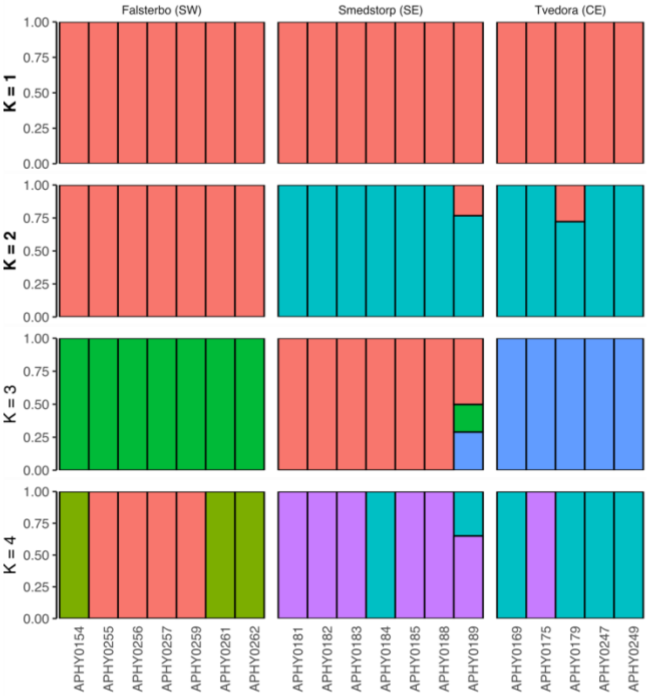

*Coenonympha pamphilus*

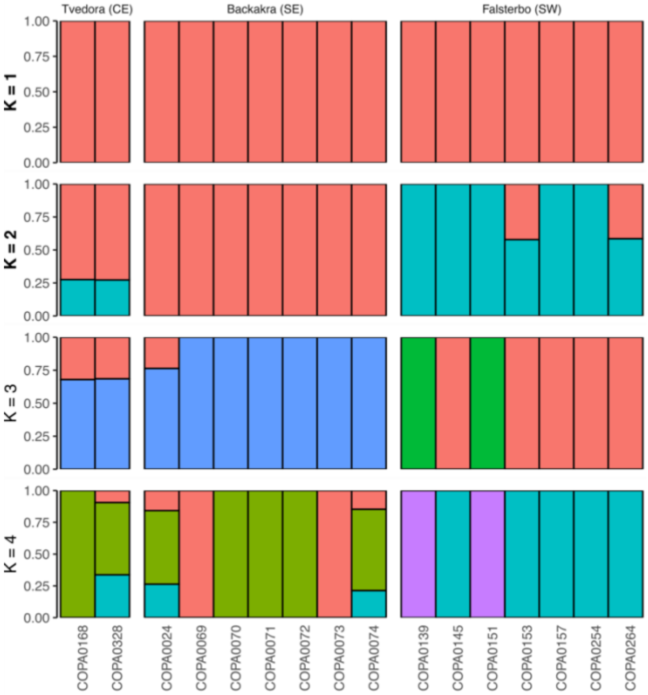



*Cupido minimus*

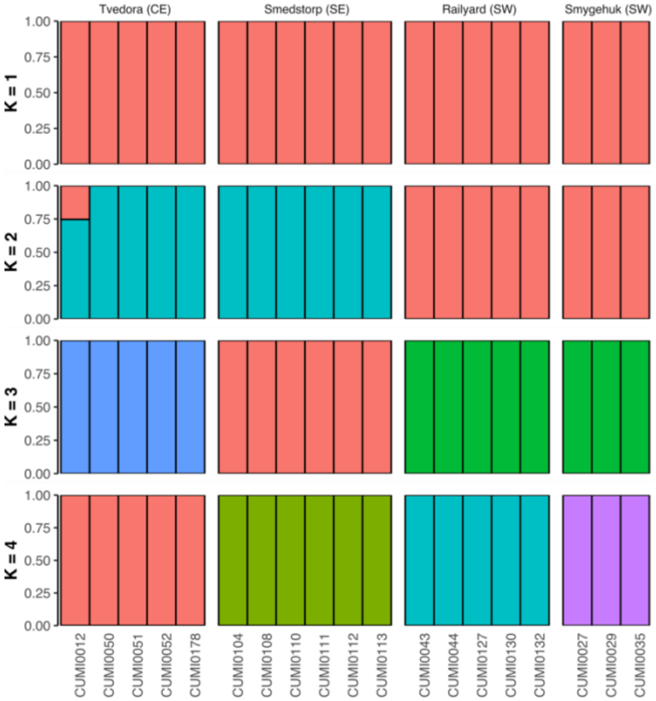



*Cyaniris semiargus*

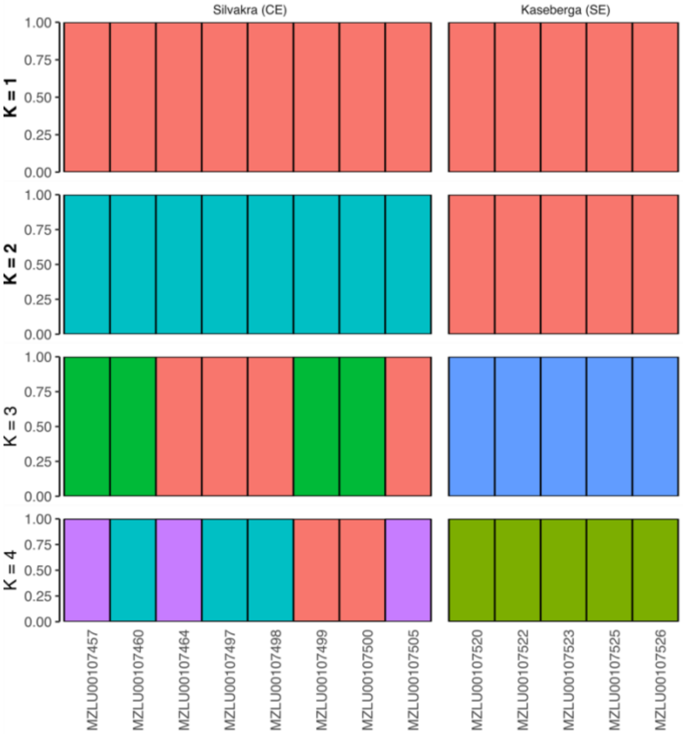



*Gonepteryx rhamni*

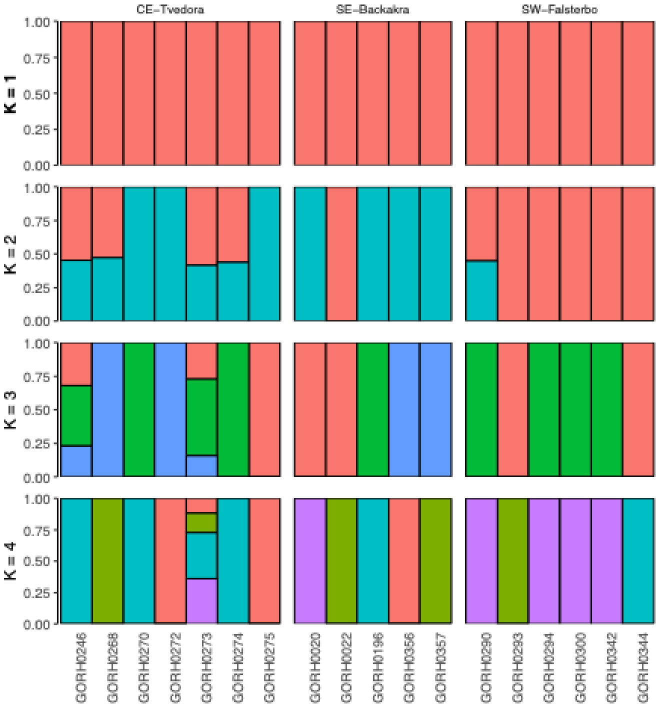

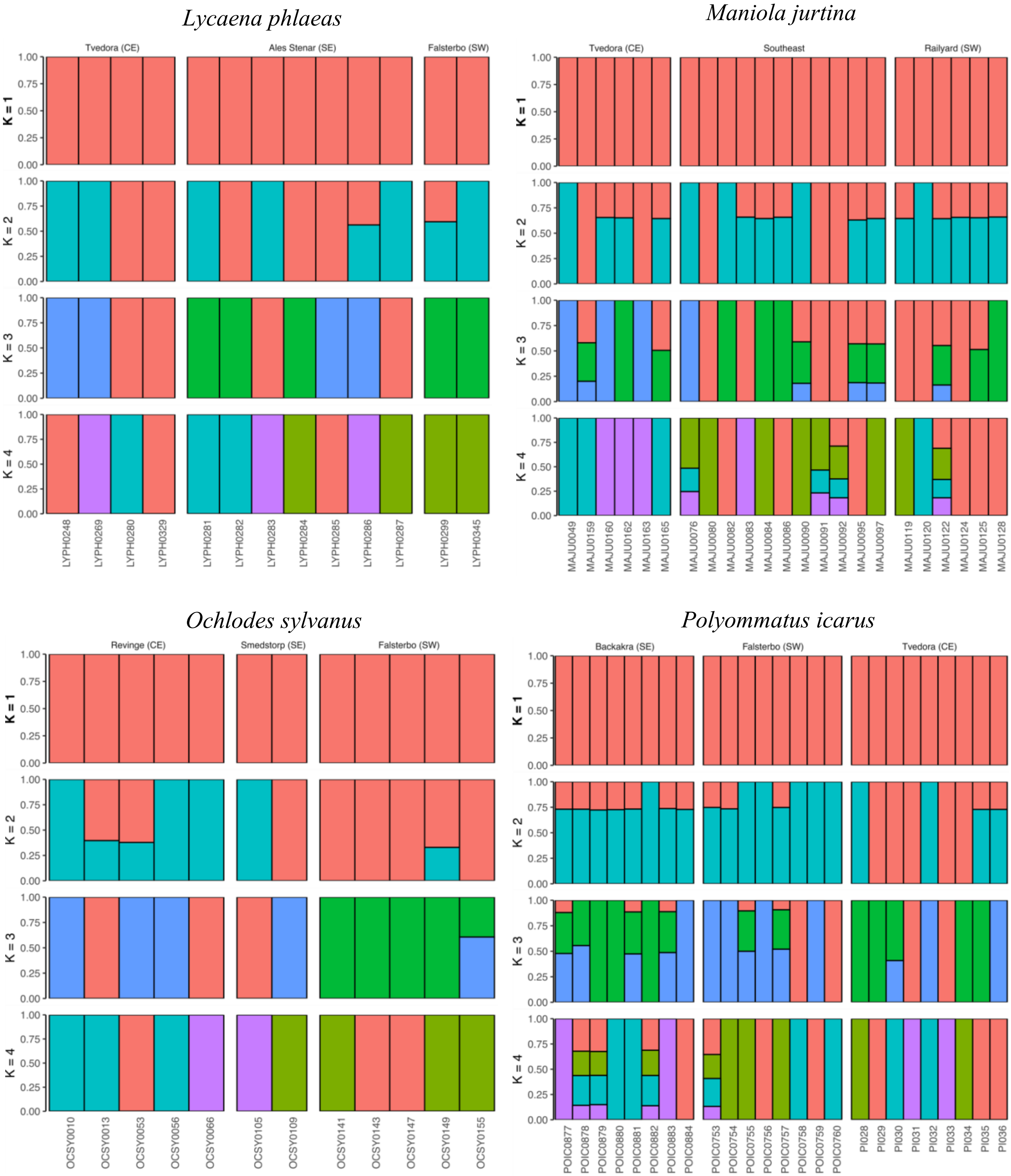


**Figure S3. Admixture results for K 1-4 for the study species.** The highest likelihood replicate for each value of K is shown for each species. Bars are individuals, grouped by sample population, colored by probability of membership to one of K clusters. Converged values of K are highlighted in bold within each species, with the highest converged value selected as the ‘best fit’ estimate of K.

### *Aglais io*

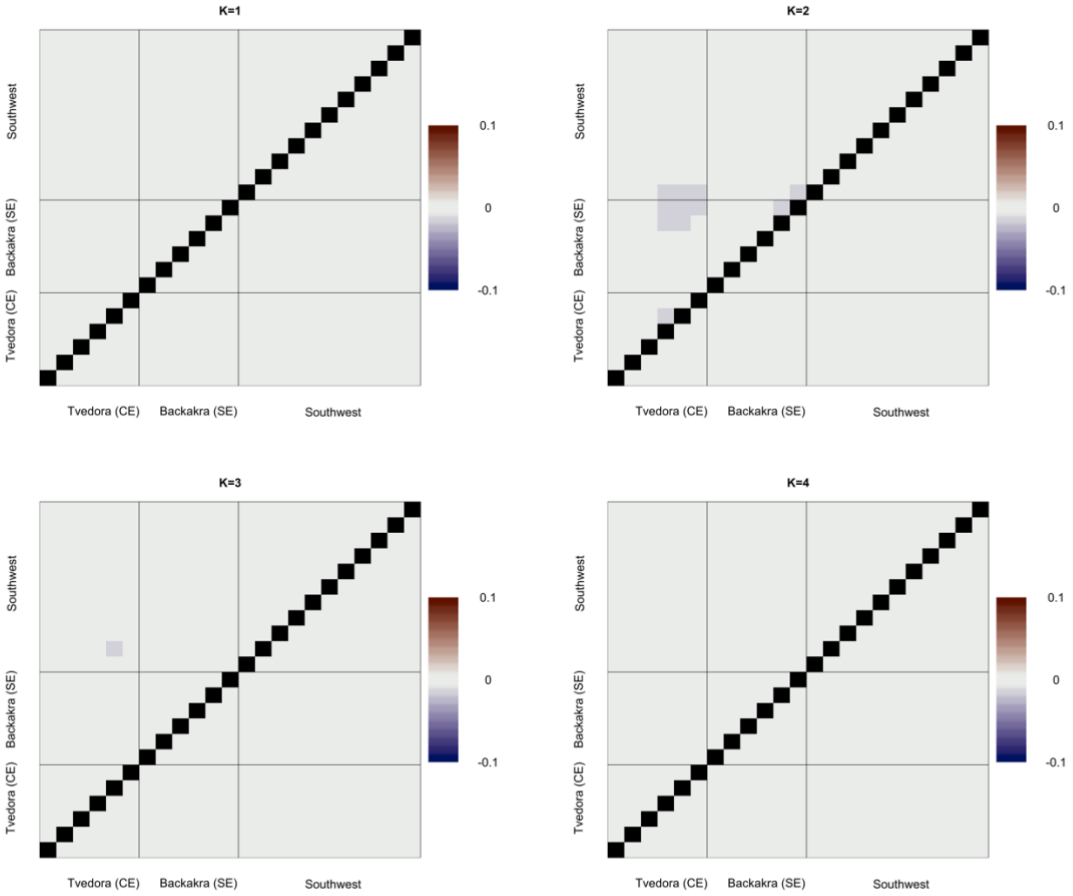

K=1
Southwest
Backakra (SE)
Tvedora (CE)
Tvedora (CE)
Backakra (SE)
Southwest
0.1
0
-0.1
K=2
Southwest
Backakra (SE)
Tvedora (CE)
Tvedora (CE)
Backakra (SE)
Southwest
0.1
0
-0.1
K=3
Southwest
Backakra (SE)
Tvedora (CE)
Tvedora (CE)
Backakra (SE)
Southwest
0.1
0
-0.1
K=4
Southwest
Backakra (SE)
Tvedora (CE)
Tvedora (CE)
Backakra (SE)
Southwest
0.1
0
-0.1

### ***Aglais urticae***

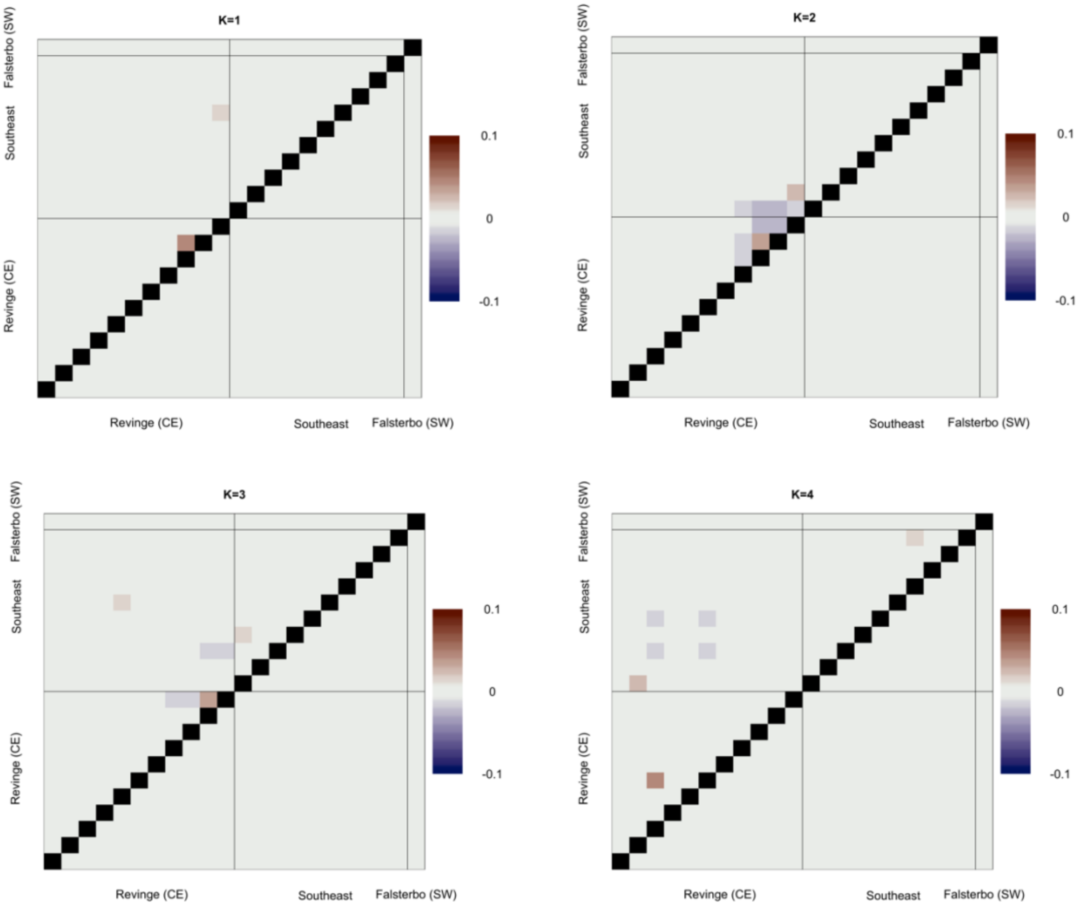

### ***Anthocharis cardamines***

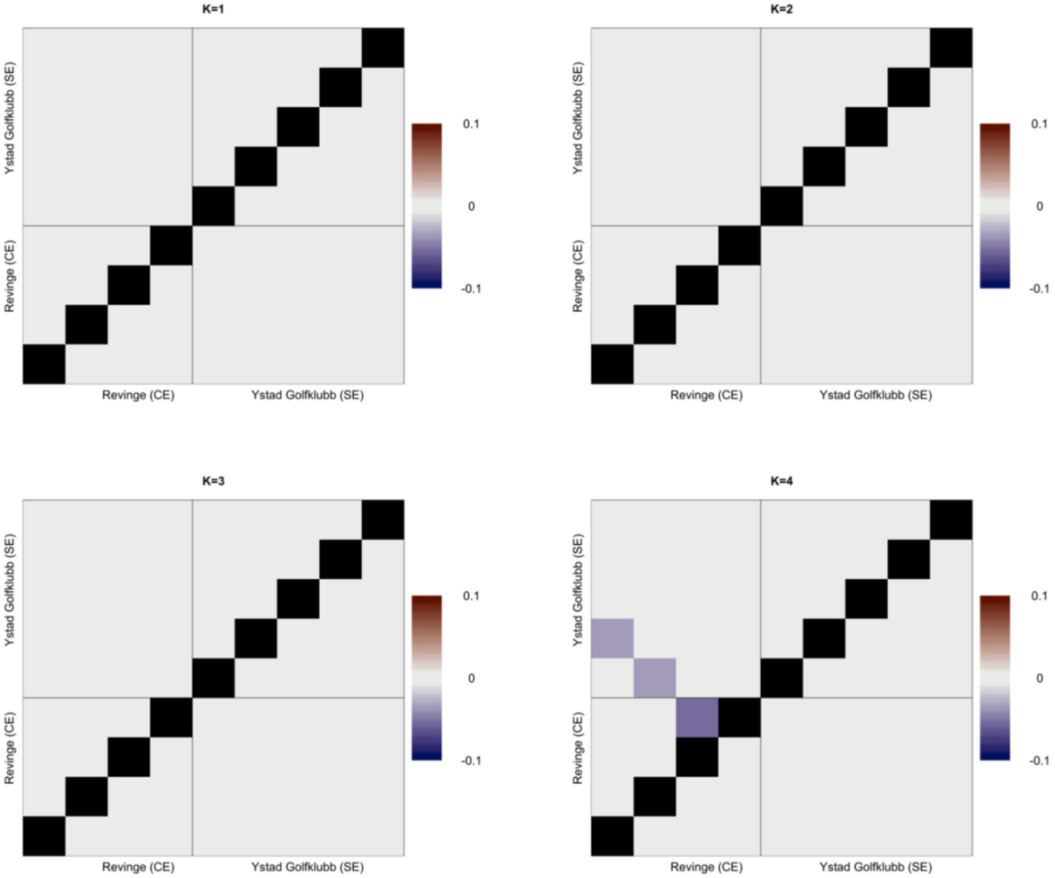

### ***Aphantopus hyperantus***

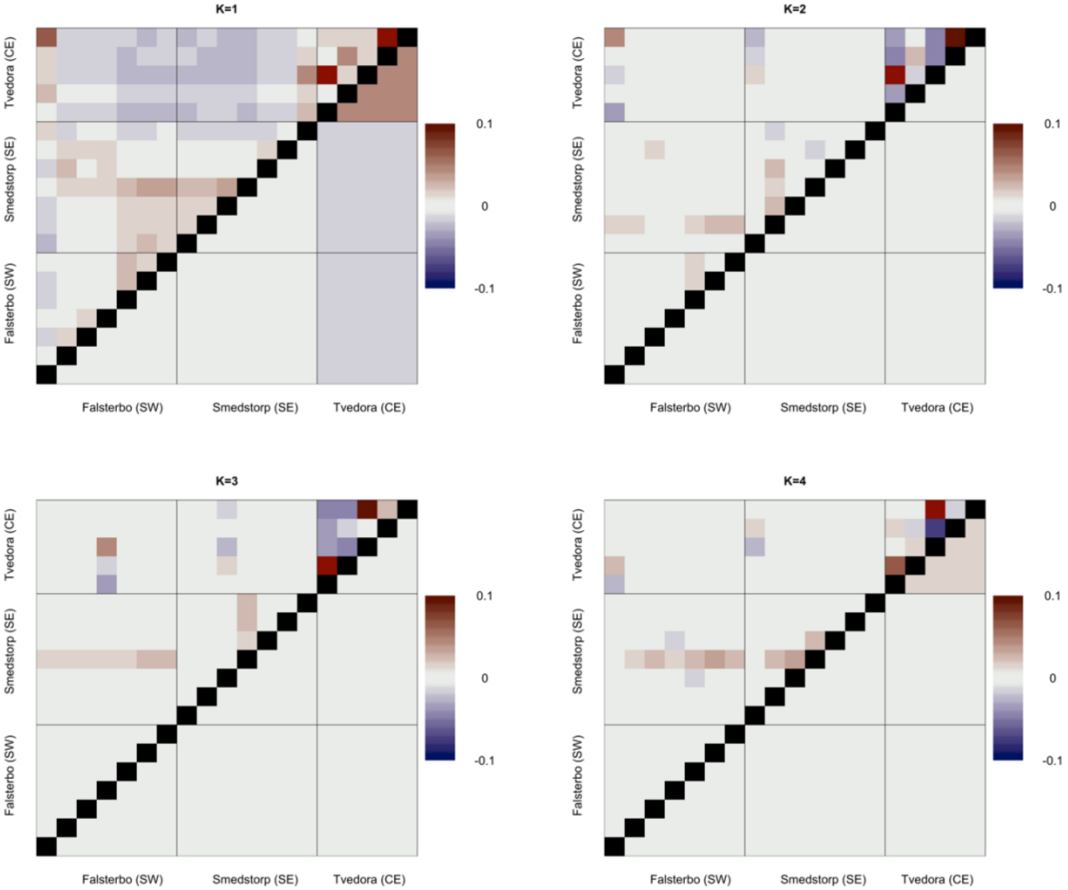

### ***Coenonympha pamphilus***

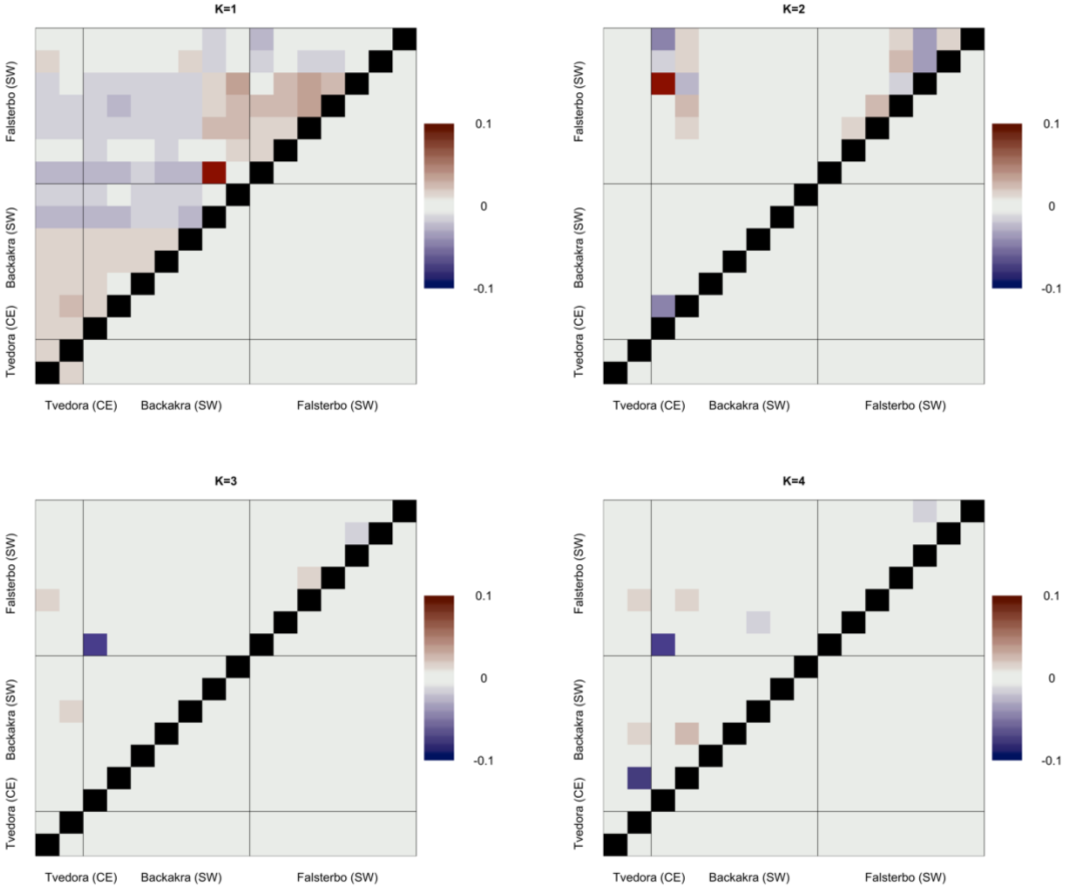

### ***Cupido minimus***

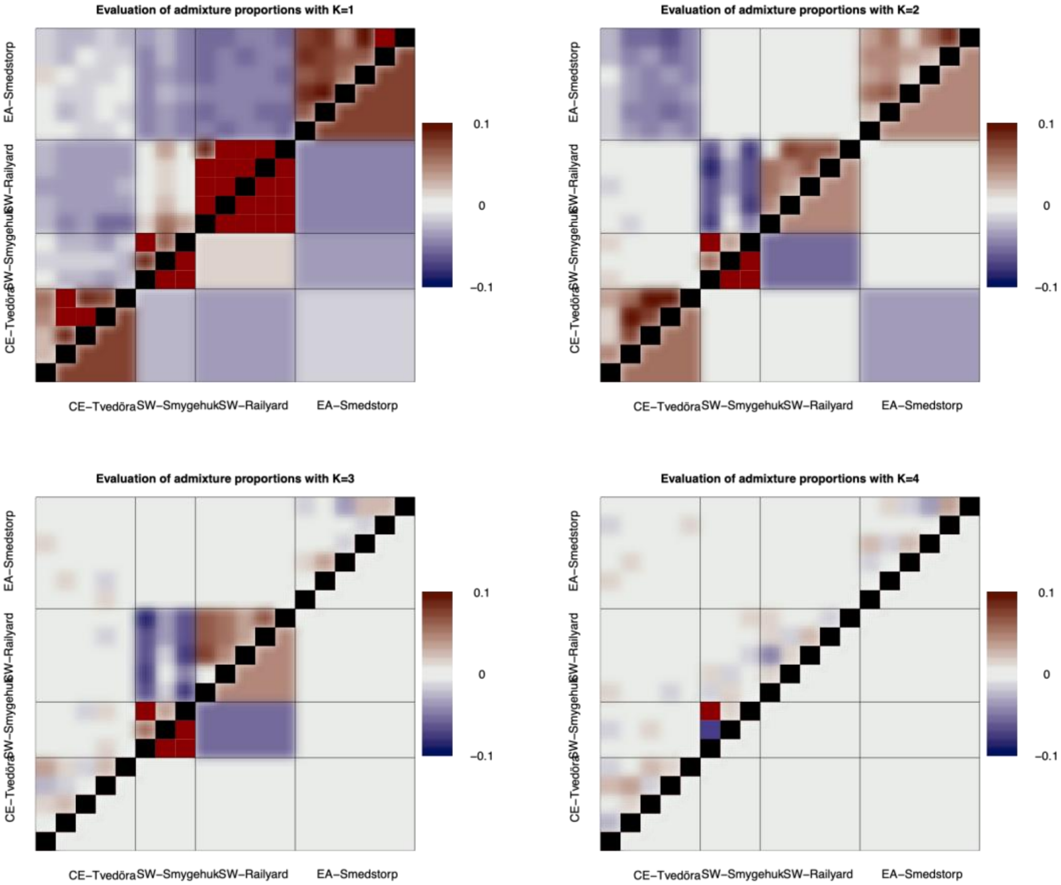

### ***Cyaniris semiargus***

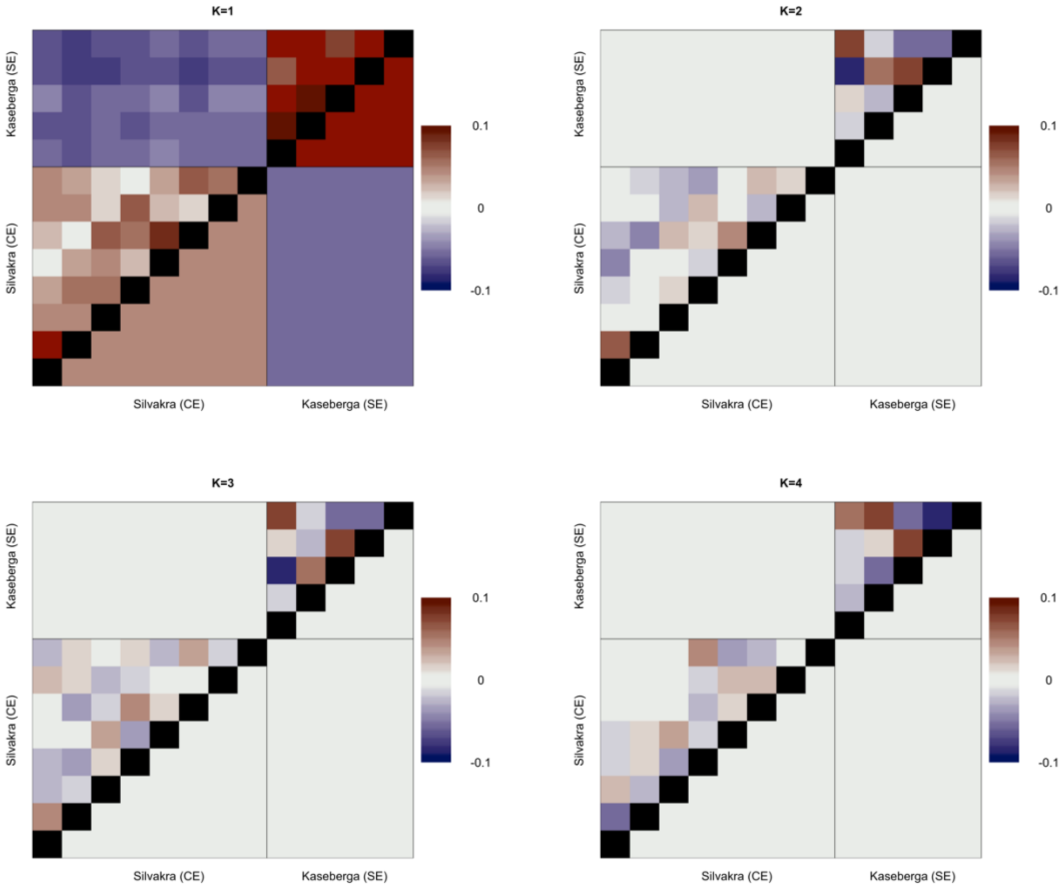

### ***Gonepteryx rhamni***

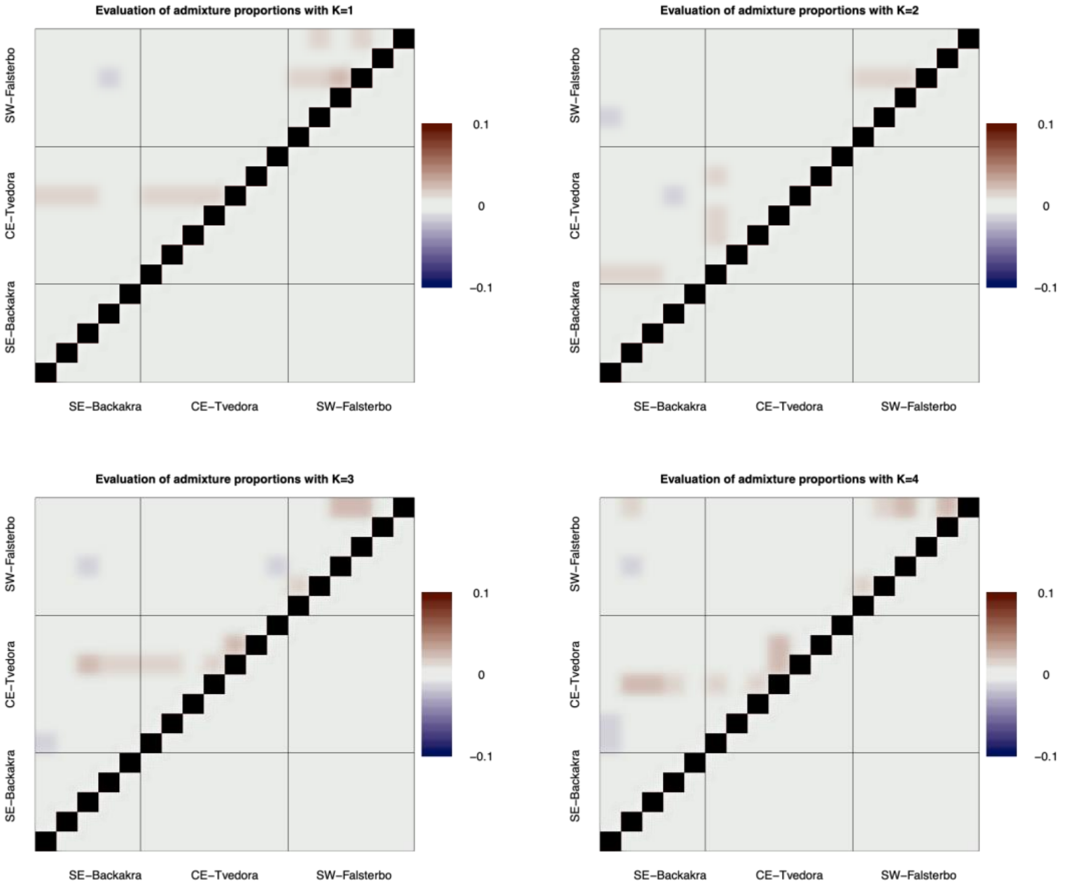

### ***Lycaena phlaeas***

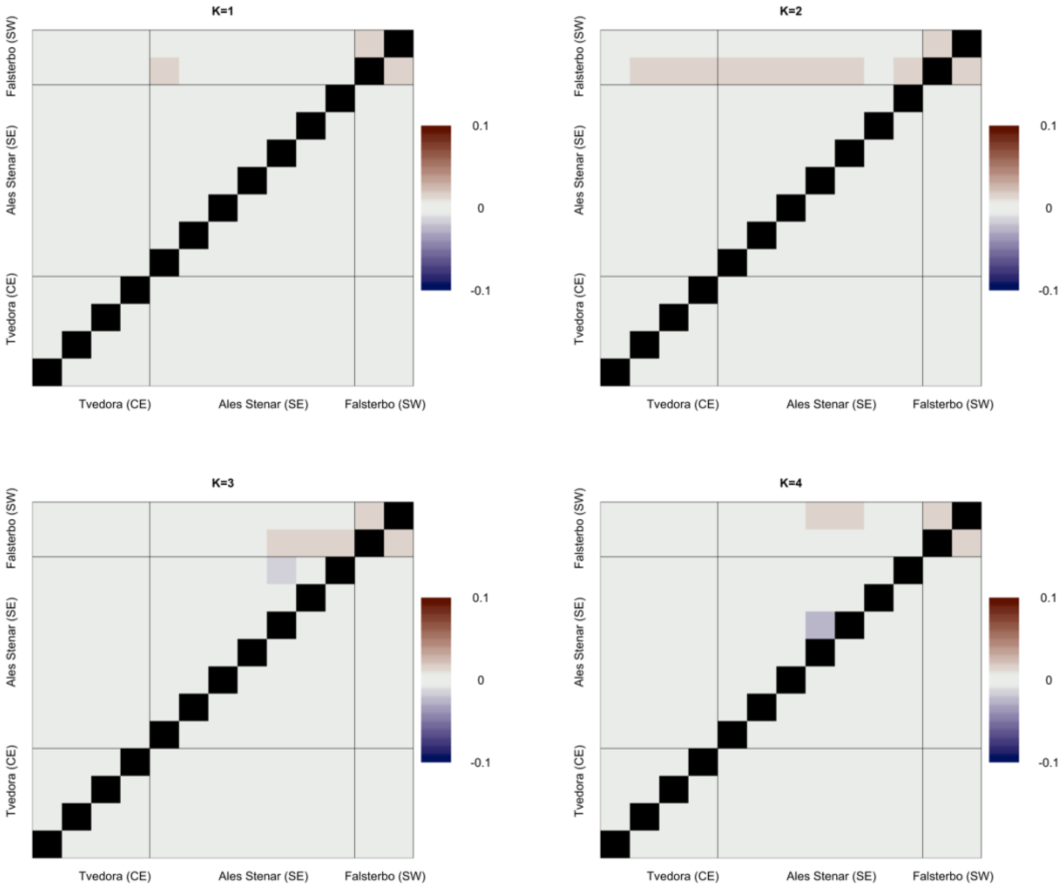

### ***Maniola jurtina***

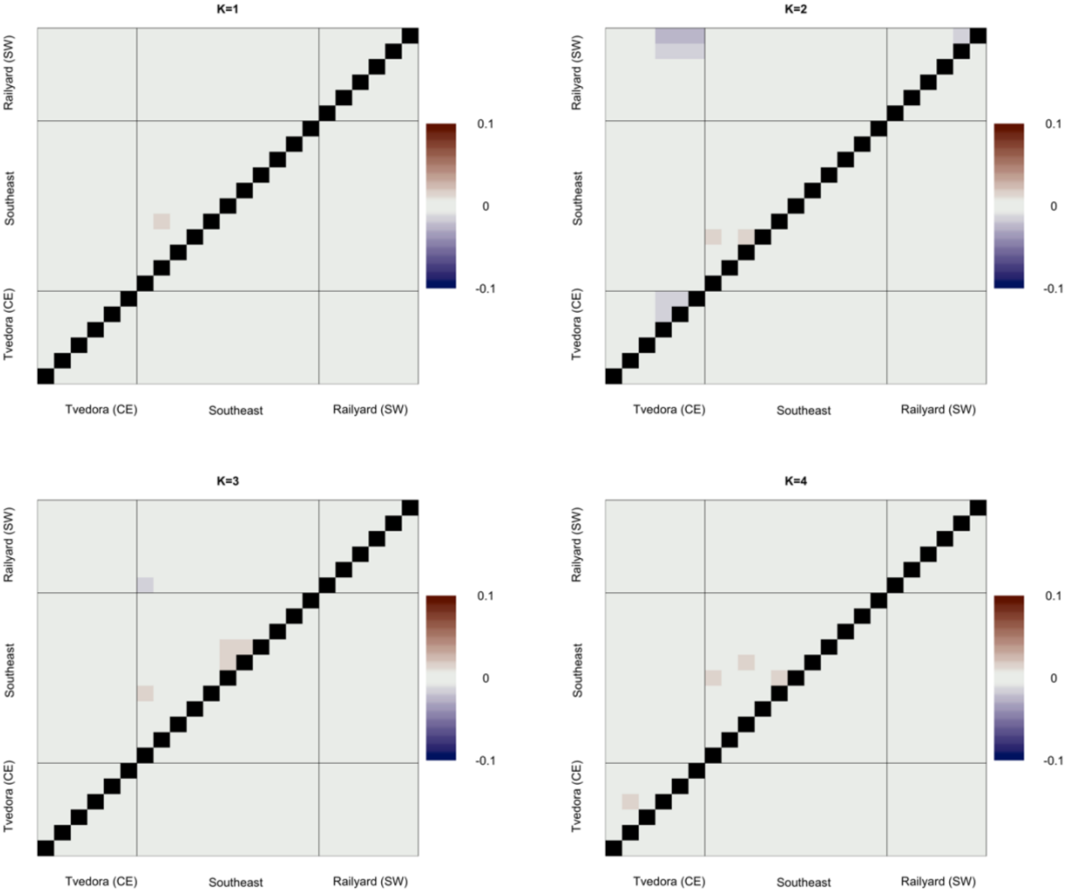

### ***Ochlodes sylvanus***

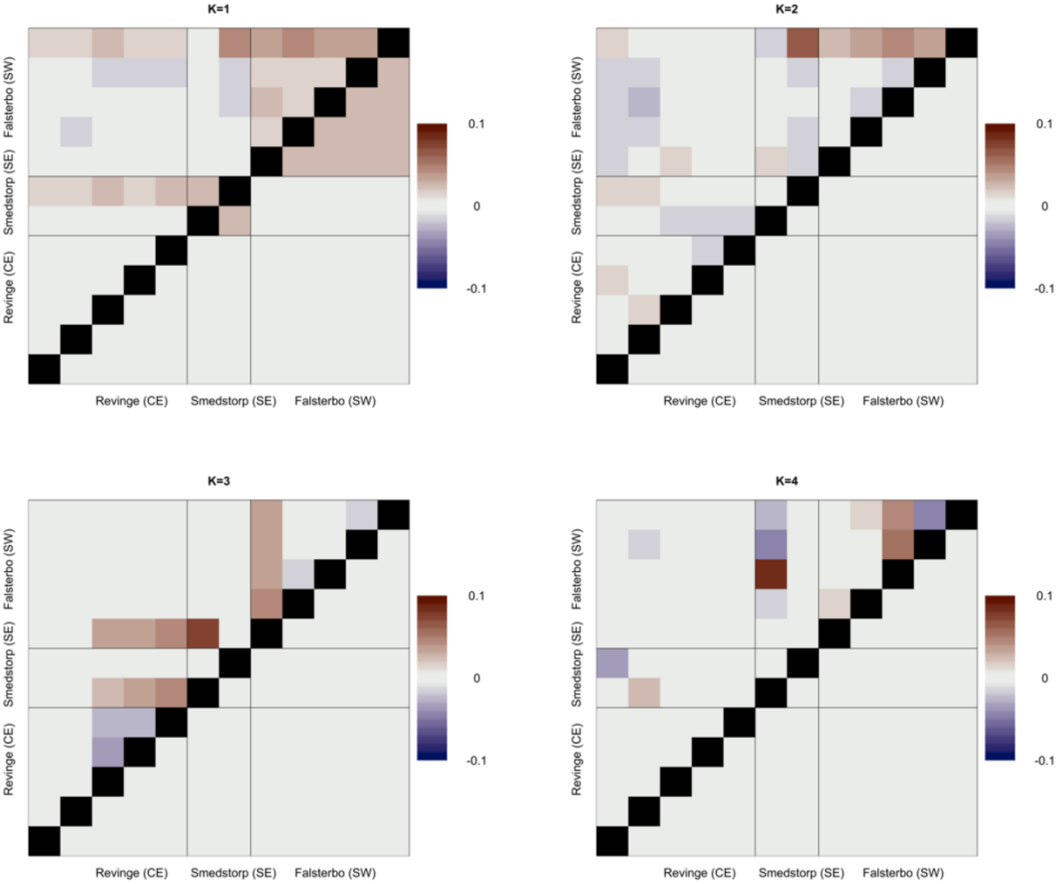

***Polyommatus icarus***

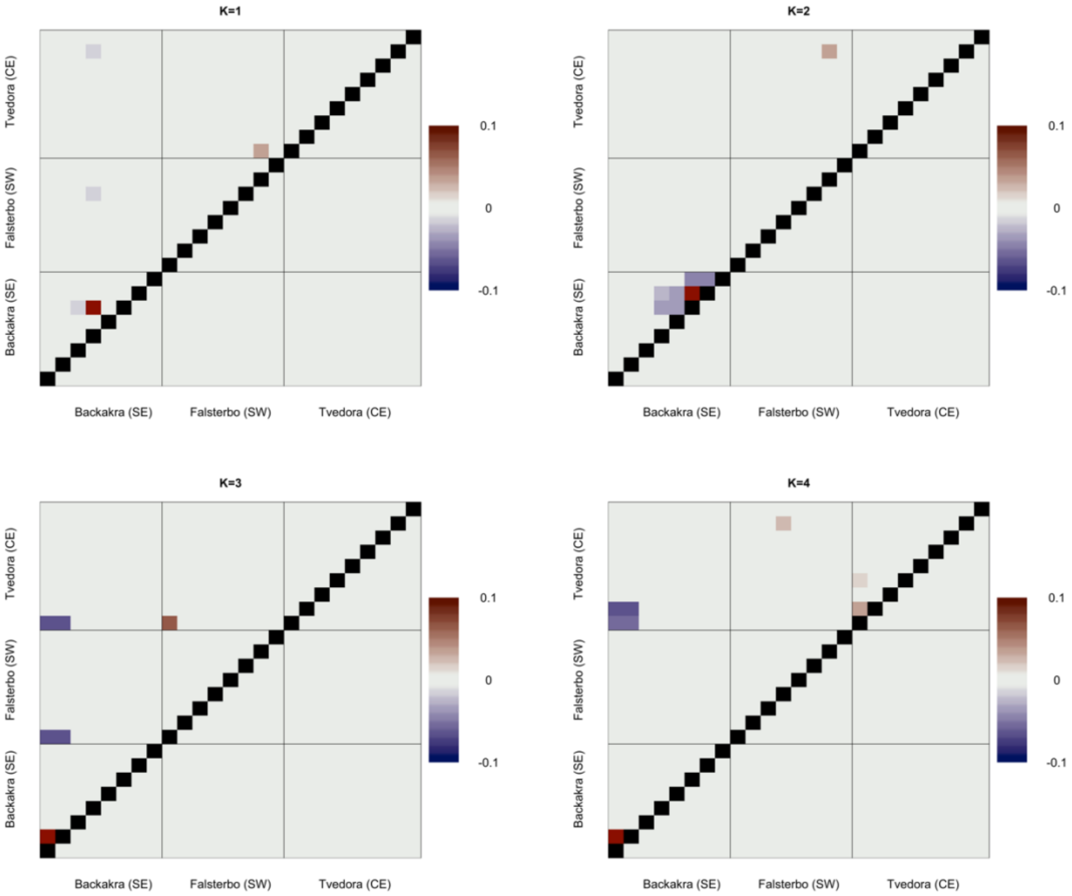



**Figure S4. Correlation of residuals for each species’ admixture analyses.** For each value of K, we assessed the goodness of fit of our data to that K model of admixture using evalAdmix (Garcia-Erill & Albrechtsen 2020), visualized here with the pairwise correlation of residuals between individuals (upper left triangle of the matrix) and sampled populations (lower right triangle of the matrix). When individuals/groups of individuals are more similar than the model suggests, they have a positive pairwise correlation. When they are more different, they have a negative. Well-fitting sample pairs have a score of 0.

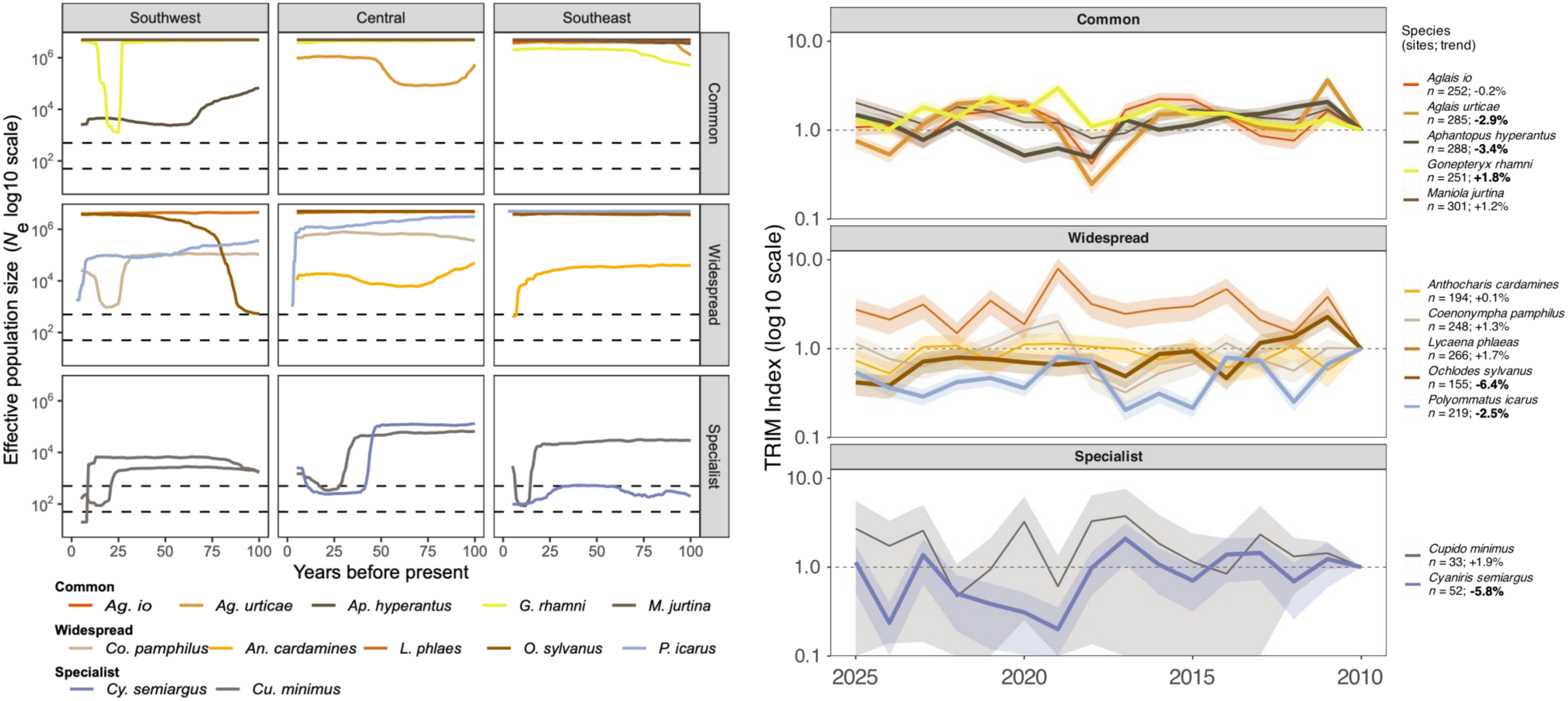


**Figure S5. Reversed plots of effective population size (left) and monitoring (right) trends.** Effective population size trends are typically depicted going backward in time, whereas monitoring trends are typically depicted going forward. In the main manuscript we plot both going forward in time for Figures 3 and 4 to make them comparable directly. To make plots similarly readable and comparable to those who may be used to the reverse in their field, we provide the exact same figures here, but with the x-axes reversed.

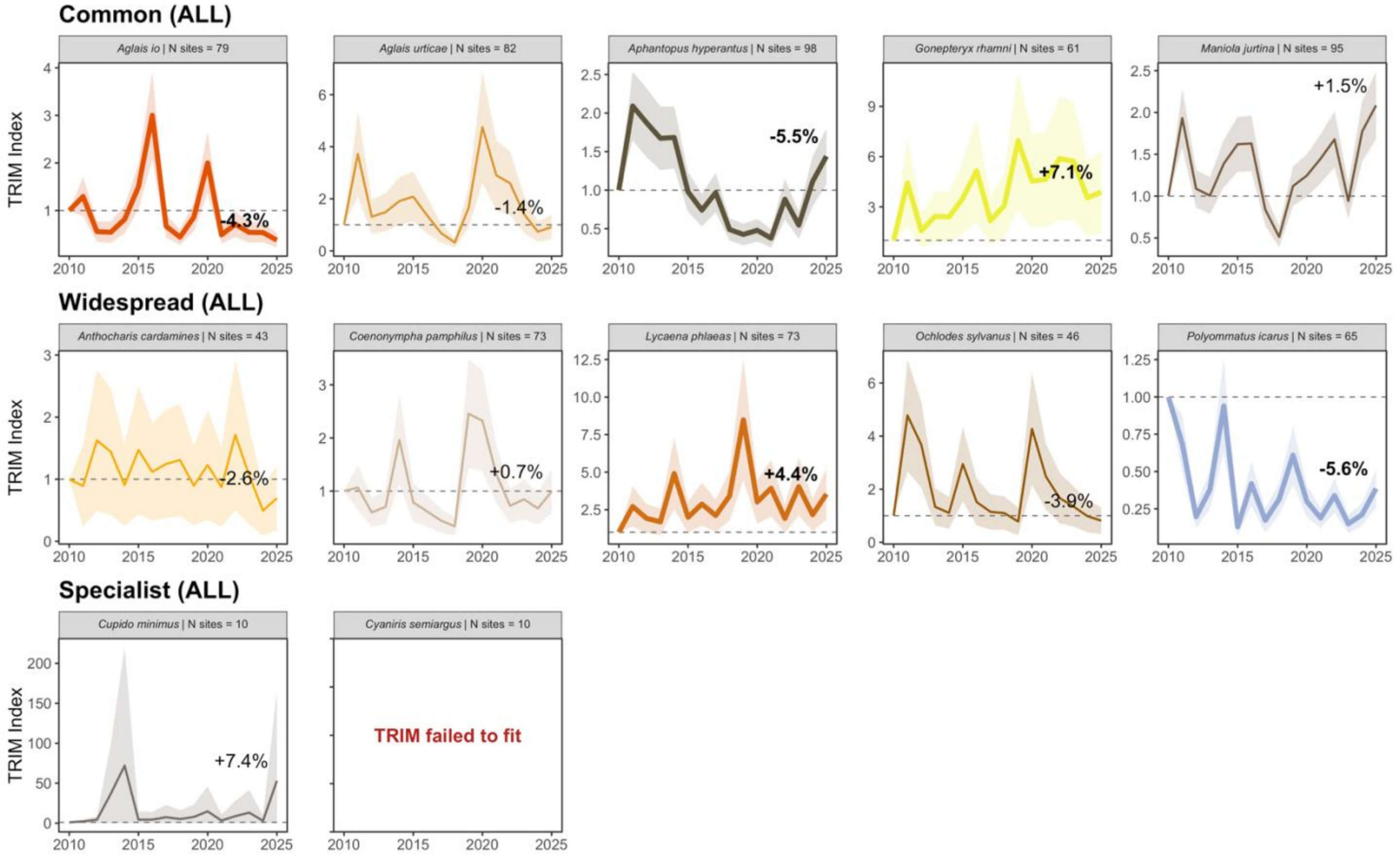

Common (ALL)
TRIM Index
Aglais io | N sites = 79
-4.3%
Aglais urticae | N sites = 82
-1.4%
Aphantopus hyperantus | N sites = 98
-5.5%
Gonepteryx rhamni | N sites = 61
+7.1%
Maniola jurtina | N sites = 95
+1.5%
Widespread (ALL)
TRIM Index
Anthocharis cardamines | N sites = 43
-2.6%
Coenonympha pamphilus | N sites = 73
+0.7%
Lycaena phlaeas | N sites = 73
+4.4%
Ochlodes sylvanus | N sites = 46
-3.9%
Polyommatus icarus | N sites = 65
-5.6%
Specialist (ALL)
TRIM Index
Cupido minimus | N sites = 10
+7.4%
Cyaniris semiargus | N sites = 10
TRIM failed to fit
2010 2015 2020 2025


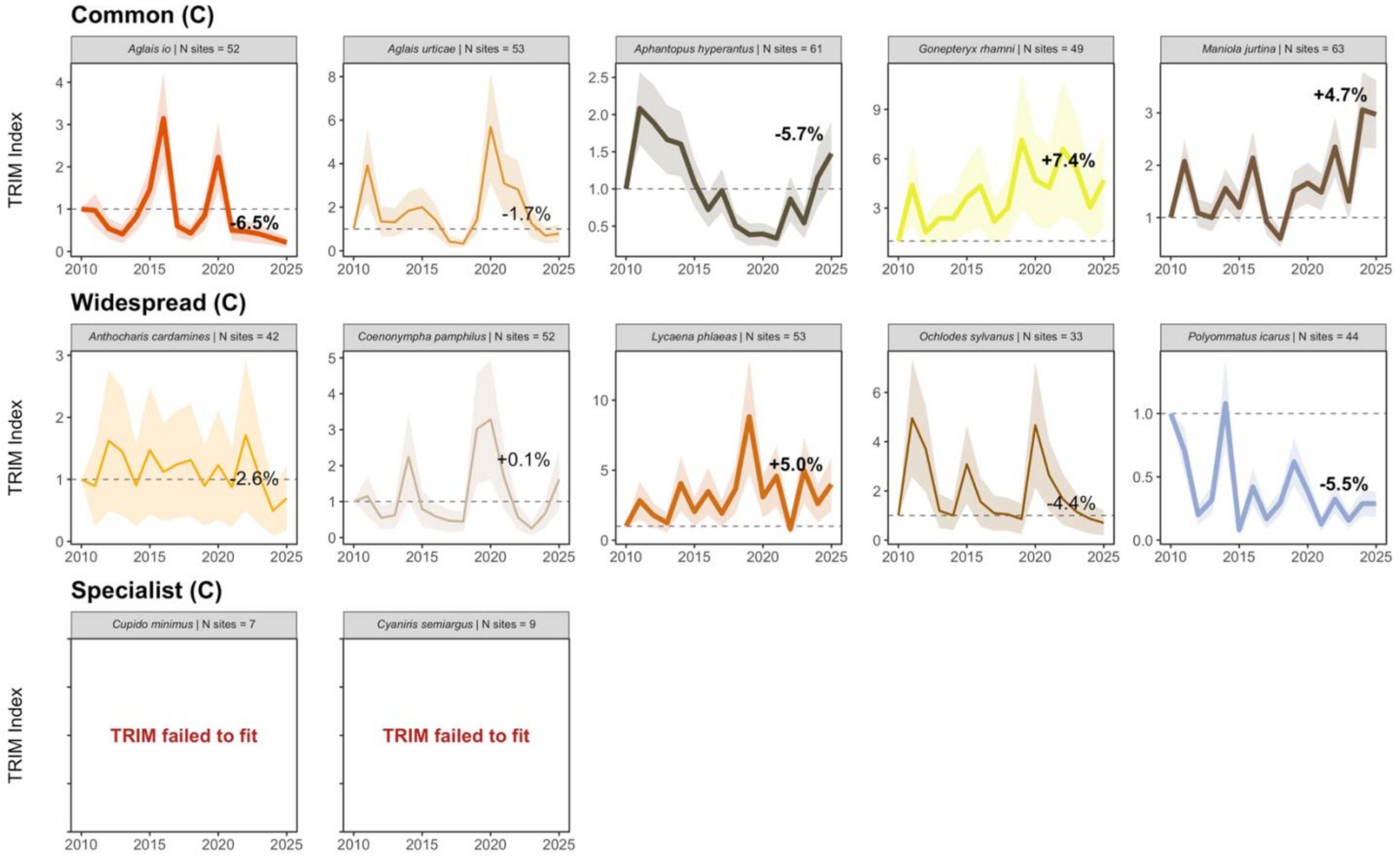

Common (C)
TRIM Index
Aglais io | N sites = 52
-6.5%
Aglais urticae | N sites = 53
-1.7%
Aphantopus hyperantus | N sites = 61
-5.7%
Gonepteryx rhamni | N sites = 49
+7.4%
Maniola jurtina | N sites = 63
+4.7%
Widespread (C)
TRIM Index
Anthocharis cardamines | N sites = 42
-2.6%
Coenonympha pamphilus | N sites = 52
+0.1%
Lycaena phlaeas | N sites = 53
+5.0%
Ochlodes sylvanus | N sites = 33
-4.4%
Polyommatus icarus | N sites = 44
-5.5%
Specialist (C)
TRIM Index
Cupido minimus | N sites = 7
TRIM failed to fit
Cyaniris semiargus | N sites = 9
TRIM failed to fit
2010 2015 2020 2025

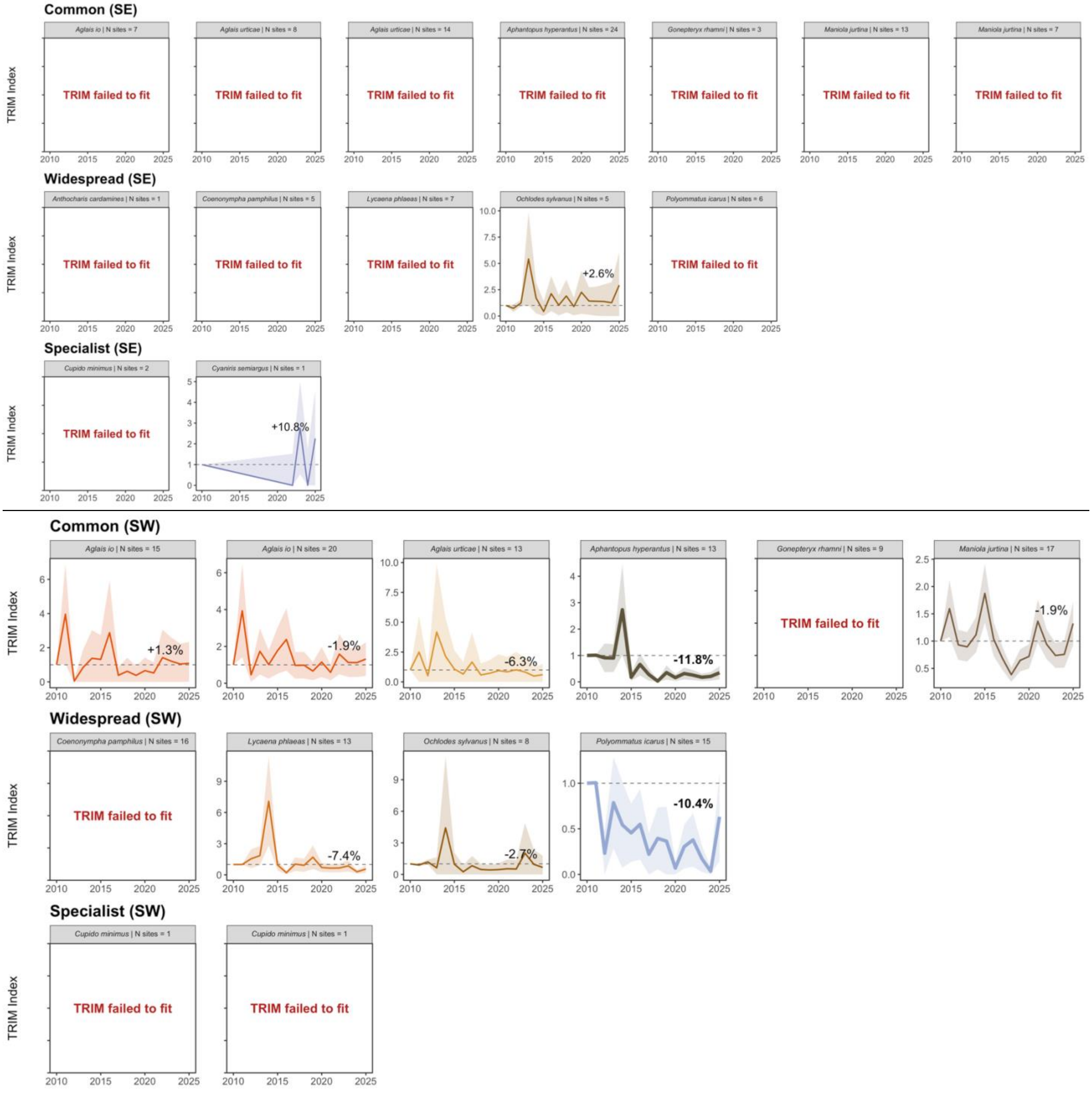


**Figure S6.** Species abundance trends fit to monitoring data (2010-2025) taken in 20 km buffers around sample sites in the three study subregions (Southwest, Southeast, and Central), as well as for the union of sites in all buffers (All). Species are grouped by category (*common*, *widespread*, *specialist*), with *M. jurtina* included in both *common* and *widespread* categories depicted with the *common* species. Lines represent the fit trend with shaded areas depicting the standard error, colored by species. The number of monitoring sites used to fit the trend and the overall percent change is given in the panel headers and on the left side of the panel. Bold lines and trend percents are ones where the fit slope of the trend differs significantly from zero. If data were insufficient to fit a trend, ‘TRIM failed to fit’ is depicted in the panel. Due to the sparsity of monitoring sites in the southwest and southeast buffer, the combined buffer trends largely reflect patterns in the central buffer.

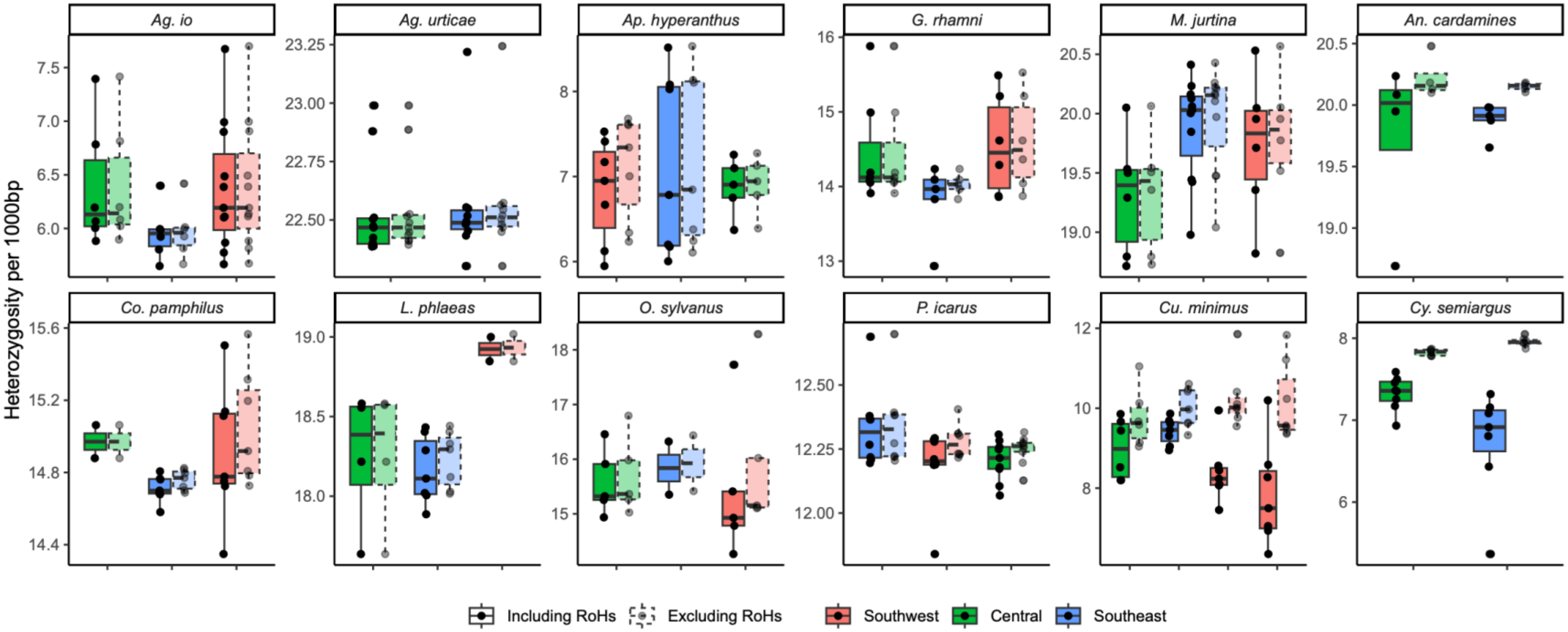


**Figure S7. Individual heterozygosity estimates adjusted for runs of homozygosity.** Here, estimates of individual heterozygosity are depicted as boxplots (solid) for sampled populations of each species, colored by the subregion in Skåne from which the samples came. These estimates were then adjusted by the individual inbreeding coefficient to approximate levels of heterozygosity outside of runs of homozygosity (hashed boxplots, faded). In the specialist species *Cu. minimus* and *Cy. semiargus*, much of the variation in heterozygosity is explained by the abundance of runs of homozygosity.

### Supplementary References


Garcia-Erill G, Albrechtsen A. 2020. Evaluation of model fit of inferred admixture proportions. Molecular Ecology Resources **20**:936–949.

Santiago E, Novo I, Pardiñas AF, Saura M, Wang J, Caballero A. 2020. Recent Demographic History Inferred by High-Resolution Analysis of Linkage Disequilibrium. Molecular Biology and Evolution **37**:3642–3653.
